# Trafficking protein TMED5 regulates plasma cholesterol and triglycerides by promoting the intracellular glycomaturation of LPL and LIPC

**DOI:** 10.64898/2026.12.17.774884

**Authors:** Mingjuan Deng, Merel Defour, Fredrik Landfors, Justina Clarinda Wolters, Jan Albert Kuivenhoven, Bart van de Sluis, Sander Kersten

**Affiliations:** Division of Nutritional Sciences, Cornell University, Ithaca, NY 14853, USA; Division of Human Nutrition and Health, Wageningen University, 6708WE Wageningen, the Netherlands; Department of Public Health and Clinical Medicine, Section of Medicine, Umeå University, S-901 87 Umeå, Sweden; Department of Pediatrics, University of Groningen, University Medical Center Groningen, 9713 GZ Groningen, the Netherlands

## Abstract

Elevated plasma cholesterol and triglycerides increase the risk of atherosclerotic cardiovascular disease. The enzymes hepatic lipase (LIPC) and lipoprotein lipase (LPL) lower plasma cholesterol and triglyceride levels. How the production of LIPC and LPL is regulated is not well understood. Here, we identify TMED5, a member of a family of cargo receptors that mediate ER-Golgi vesicular transport, as a protein required for the intracellular processing of LIPC and LPL. In *Tmed5*-/- mice, the glycomaturation of LIPC and LPL is impaired, leading to the accumulation and secretion of partially inactive LIPC and LPL by the liver and adipose tissue, respectively. Consequently, plasma cholesterol and triglycerides are significantly elevated. Restoration of TMED5 levels in the liver of *Tmed5*-/- mice normalized LIPC and plasma cholesterol levels but not triglycerides. Overall, our data indicate that TMED5 is a novel determinant of plasma cholesterol and triglycerides by promoting the glycomaturation of LIPC and LPL.

## INTRODUCTION

Atherosclerotic cardiovascular disease (ASCVD) is the leading cause of morbidity and premature death worldwide. Elevated plasma cholesterol and triglyceride levels are well recognized to increase the risk of ASCVD^1,2^. Accordingly, lipid-lowering therapies are the cornerstone of ASCVD prevention and management. Cholesterol and triglycerides are transported in the blood as components of lipoproteins. Cholesterol is mainly carried in low-density and high-density lipoproteins, while triglycerides are mainly transported in very low-density lipoproteins and chylomicrons. Circulating concentrations of these lipids are determined by lipoprotein production—primarily in the liver and intestine—by intravascular lipolysis and remodeling, and by the uptake of lipoprotein particles and their lipid components by the liver and peripheral tissues.

Two enzymes that play a crucial role in regulating plasma lipid levels are lipoprotein lipase (LPL) and hepatic lipase (LIPC)^3,4^. LPL catalyzes the hydrolysis of circulating triglycerides. It is produced as a glycoprotein by parenchymal cells in adipose tissue, heart, and skeletal muscle. LIPC is structurally and functionally similar to LPL^5,6^. Two major differences are that LIPC is produced exclusively in the liver and also carries phospholipase activity.

In the last 2 decades, our understanding of the intra- and extracellular regulation of LPL has improved significantly. Intracellularly, LPL maturation depends on the protein Lipase Maturation Factor 1 (LMF1), an intracellular molecular chaperone in the endoplasmic reticulum (ER) required for the proper folding, disulfide bond formation, assembly, and subsequent secretion of LPL^7^. LPL quality control and ER-associated degradation, in turn, are mediated by the SEL1L-HRD1 complex^8^. Consequently, in the absence of LMF1 or SEL1L, LPL is retained in the ER and accumulates as immature LPL.

After LPL is secreted, endothelial GPIHBP1 picks up LPL and transports it to the capillary surface ^9^. On the capillary surface, LPL is subject to extensive regulation by two groups of circulating proteins (5). The first group consists of the apolipoproteins C1, C2, C3, E, and A5, and the second group consists of three members of the angiopoietin-like protein family (ANGPTL): ANGPTL3, ANGPTL4, and ANGPTL8^4,10^.

Compared to LPL, much less is known about LIPC production, regulation, and function. One of the functions of LIPC is remodeling HDL by hydrolyzing HDL phospholipids and triglycerides, thereby promoting HDL turnover ^5^. Recently, a gain-of-function variant was identified in the *LIPC* gene leading to familial combined hypocholesterolemia in humans and reduced atherosclerosis in mice^11,12^. Using *Ldlr*-/- mice, the cholesterol-lowering and anti-atherogenic action of the LIPC variant was shown to be independent of LDLR. These data have renewed interest in LIPC and suggest that LIPC could be a target for cholesterol lowering.

An important regulator of plasma lipids is PPARα. PPARα is a transcription factor that is activated by fatty acids and other lipids, as well as by fibrate drugs used in the treatment of hyperlipidemia^13,14^. In the liver, PPARα controls the expression of numerous genes involved in nearly every branch of lipid metabolism, including fatty acid uptake, fatty acid (de)activation, mitochondrial and peroxisomal fatty acid oxidation, ketogenesis, lipoprotein production and clearance, and the synthesis and degradation of triglycerides and lipid droplets^15,16^. Because many PPARα target genes play a direct role in hepatic and whole-body lipid metabolism, PPARα regulation could be used as a screening tool to identify novel genes of interest involved in lipid metabolism. For example, *ANGPTL4* was originally cloned as a PPARα target gene^17^. Subsequent studies showed that ANGPTL4 is a key regulator of plasma triglyceride clearance by promoting the unfolding and degradation of LPL^18^. A similar case can be made for Fibroblast Growth Factor 21^19–21^.

TMED5, also referred to as p28, p24γ2, and CGI-100, is a member of the p24 protein family^22,23^. p24 proteins likely function as cargo-interacting receptors that regulate the selective trafficking, sorting, and quality control of secretory proteins between the endoplasmic reticulum and Golgi apparatus^24^. In addition, p24 proteins are part of COPII- and COPI-coated vesicles. While TMED2 and TMED10 were shown to contribute to the exchange of cholesterol and ceramides at ER-Golgi membrane contact sites^25^, there is no clear connection between TMED proteins and the regulation of plasma lipid metabolism.

Here we screened for novel genes regulated by PPARα and identified *TMED5* as a fasting and PPARα-induced gene in the liver. Subsequent studies showed that TMED5 lowers plasma cholesterol and triglyceride levels in mice by supporting the intracellular glycomaturation of LIPC and LPL in hepatocytes and adipocytes, respectively. Our data demonstrate that TMED5 is a novel regulator of plasma cholesterol and triglyceride levels.

## METHODS AND MATERIALS

### Mouse studies

#### Studies in PPARα-/- mice

Male wild-type and *Pparα*^-/-^ mice on an Sv129 background were obtained from the Jackson Laboratory (Bar Harbor, ME). All mice were maintained on a 12-hour light-dark cycle with ad libitum access to chow and water. For PPARα agonist treatment, five-month-old wild-type and *Pparα*^-/-^ mice were fed a diet containing Wy14643 (0.1% w/w of feed) for 5 days. For the fasting experiment, five-month-old wild-type and PPARα^-/-^ mice were fasted for 24 hours. At the end of each study, blood was collected via orbital puncture under isoflurane anesthesia into EDTA tubes. Mice were euthanized via cervical dislocation, after which tissues were collected and snap-frozen in liquid nitrogen.

### Studies in hepatic Tmed5-overexpressing mice

Male 8-week-old C57BL/6J mice were purchased from Charles River Laboratories (Sulzfeld, Germany) and maintained on a 12-h light-dark cycle with ad libitum access to chow and water. Adeno-associated viruses were administered in a volume of 100 μL via the tail vein. Animals were injected intravenously with different amounts of AAV, ranging from 2.5*10^10^, 1*10^11^, 2.5*10^11^, and 6*10^11^ genomic copies, to determine the dose required for a significant increase in hepatic *Tmed5* expression.

For the high-fat feeding study, male wild-type C57BL/6 mice (9–12 weeks old) were injected with 6*10^11^ genomic copies of AAV-*Gfp* or AAV-*Tmed5*. Two weeks after injection, the mice were placed on a high-fat diet containing 60% energy as fat (D12492, Research Diets, Inc, New Brunswick) for 12 weeks. During the entire study, the mice were individually housed. For the fasting experiment, male wild-type C57BL/6 mice at 9–12 weeks of age were injected with 6*10^11^ genomic copies of AAV-*Gfp* or AAV-*Tmed5*. Three weeks after injection, mice were fasted for 24 hours or remained on an ad libitum chow diet. At the end of both studies, blood was collected via orbital puncture under isoflurane anesthesia. Immediately thereafter, mice were euthanized by cervical dislocation, after which tissues were excised, weighed, and snap-frozen in liquid nitrogen or prepared for histology. Frozen samples were stored at −80°C. The above animal experiments were performed according to the procedures approved by the Central Committee for Animal Experimentation (CCD) (AVD104002015236) and the Local Animal Ethics Committee of Wageningen University (2016.W-0093.012, 2016038, 2003069).

### Generation of whole-body Tmed5-/- mice

A whole-body *Tmed5* knockout mouse model (*Tmed5*-/-) was generated by CRISPR/Cas9-mediated gene editing as previously described^26^. Briefly, FVB females were superovulated by injection with 5 IU Folligonan (0.2 mL i.p.) and 48 h later with 5 IU Chorulon (0.2 mL i.p.). The next day, zygotes were isolated from the infundibulum and injected with 100 ng/µL Cas9 RNA + 50 ng/µL sgRNA *Tmed5* (AGTAAGTTGGAGCACAATACAGG)(TTTGCACGGGCTTTGATAGTGGG). Injected zygotes were incubated overnight at 37°C and transferred to the infundibulum of pseudopregnant females. Offspring carrying targeted mutations resulting in a deletion of exon 2 of the *Tmed5* gene were selected for breeding with wild-type C57BL/6J mice. Germline transmission of the mutation was verified.

### Basic metabolic characterization of fed and fasted whole-body Tmed5-/- mice

The wild-type and *Tmed5*-/- mice on a C57BL/6J background were generated by crossings between heterozygous mice, homozygous and heterozygous mice, and wild-type and heterozygous mice. Ninety-six male and female wild-type and homozygous *Tmed5*-/- mice between 14.5 and 18 weeks of age were used for the study. The mice fed ad libitum had constant access to chow and water until euthanasia at 8.00-10.00 in the morning. The fasted mice had their food taken away from 16.00 until euthanasia at 8.00-10.00 the next morning. The experiment was performed in 5 batches of mice between September 2024 and February 2025. Sample size calculation yielded 12 mice/group. However, due to availability from breeding, the number of mice per group varied from 11 to 15. Missing values are due to sample unavailability or failure of quality control. At the end of the study, blood was collected via orbital puncture under isoflurane anesthesia. Immediately thereafter, mice were euthanized by cervical dislocation, after which tissues were excised, weighed, and snap-frozen in liquid nitrogen or prepared for histology. Frozen samples were stored at −80°C. Subsequent biochemical analyses for all 98 mice were done in one run. The above animal experiments were performed according to the procedures approved by the Central Committee for Animal Experimentation (CCD) (AVD10500202115553) and the Local Animal Ethics Committee of the University of Groningen (2115553-01-009).

### Liver-specific restoration of Tmed5 in whole-body Tmed5-/- mice

For this experiment, female wild-type and *Tmed5*-/- mice between 9 and 12 weeks of age on a C57BL/6J background (N=11-12 per group) were injected intravenously with 1*10^11^ genomic copies of AAV-*Gfp*/AAV-*Tmed5* in a volume of 100 μL PBS via the retro-orbital route. After three weeks, mice were fasted for 24 hours before euthanasia. This animal experiment and the other studies outlined below were performed according to the procedures approved by the Institutional Animal Care and Use Committee of Cornell University under protocol number 2024-0232.

### Oral lipid tolerance test

For this experiment, male wild-type and *Tmed5*-/- mice between 8 and 11 weeks of age on a C57BL/6J background were fasted for 24 hours (N=13-15 per group). At baseline, a small blood sample was collected from the tail vein. Shortly thereafter, the mice were administered olive oil (10 μL per g body weight) via oral gavage. Blood samples were collected from the tail vein every hour for the next 5 hours. The blood samples were centrifuged (15 min, 5000 rpm, 4°C) and the plasma was used for measurement of triglycerides using an enzymatic kit (Elabscience, #E-BC-K261-M).

### VLDL production test

For this experiment, male wild-type and *Tmed5*-/- mice between 16 and 19 weeks of age on a C57BL/6J background were fasted for 24 hours (N=12 per group). At baseline, a small blood sample was collected from the tail vein. Shortly thereafter, the mice were injected retro-orbitally with Tyloxapol (500 mg/kg body weight; 15% solution in PBS). Blood samples were collected from the tail vein every 30 min for the next 150 minutes. The blood samples were centrifuged (15 min, 5000 rpm, 4°C), and the plasma was used for measurement of triglycerides using an enzymatic kit (Elabscience, #E-BC-K261-M).

### Pre- and post-heparin lipase activity assay

For this experiment, female wild-type and *Tmed5*-/- mice on a C57BL/6J background were fasted for 24 hours (N=15-16 per group, 8-14 weeks of age). At baseline, a small blood sample was collected from the tail vein, representing pre-heparin plasma. The mice were subsequently injected intravenously via the tail vein with heparin (200 U/kg body weight). To collect post-heparin blood, after 5 minutes, the mice were anesthetized with isoflurane (3-4%) delivered in 100% oxygen, followed by blood collection into EDTA tubes via eye extraction. Mice were then euthanized by cervical dislocation. The blood samples were centrifuged (15 min, 5000 rpm, 4 °C), and the plasma was used for lipase measurement using various assays outlined below.

### Enzchek lipase assay

5 μL of plasma/medium samples were combined with 100 μL of the 1x assay buffer (0.15 M NaCl, 20 mM Tris-HCl, pH 8.0, 1.5% fatty-acid free BSA, 0.05% Zwittergent® 3–14 Detergent (Sigma-Aldrich; 693017) and 0.62 μM the EnzChek lipase fluorescent substrate (Thermo Fisher Scientific; E33955)) in 96-well black clear-bottom plates. Fluorescence was measured (excitation 482 nm, emission 515 nm) in technical duplicates for each lysate (0–40 min, 37°C) on a Spectra Max ID3 plate reader (Molecular Devices). Relative lipase activity was determined by calculating the linear slope of the curve and subtracting the background (assay buffer only) slope readings^27,28^.

### Triglyceride lipase activity assay using hyperlipidemic plasma

Hyperlipidemic plasma was collected from *Tmed5*-/- mice after an oral gavage with olive oil. Specifically, *Tmed5*-/- mice at 12-16 weeks of age were fasted for 24 hours and then administered olive oil (10 μL per g body weight) via oral gavage. Two hours after gavage, the mice were anesthetized with isoflurane, followed by blood collection into EDTA tubes via eye extraction. Mice were then euthanized by cervical dislocation. The blood samples were centrifuged (15 min, 5000 rpm, 4 °C), and the plasma was used as hyperlipidemic plasma.

10 μL of sample plasma was combined with 1x working buffer (150 mM Tris-HCl, pH 8.5, 100 mM NaCl, 1% fatty acid-free BSA, 10 IU/mL heparin) with or without 5 μL of hyperlipidemic plasma, to a final volume of 100 μL. After incubation at 37°C for three hours, 4 μL of the reaction mixture was used to measure non-esterified fatty acid (NEFA) levels using an enzymatic kit (Elabscience, #E-BC-K014). Triglyceride lipase activity was assessed based on the increase in NEFA levels attributable to the addition of hyperlipidemic plasma, calculated as the difference in NEFA levels between paired reactions with and without hyperlipidemic plasma.

### EnzChek phospholipase A1 Assay

Female wild-type and *Tmed5*⁻/⁻ mice on a C57BL/6J background, aged 11–14 weeks (n = 5 per group), were euthanized in the ad libitum-fed state. Plasma and fresh liver explant medium were collected for measuring phospholipase A1 activity. Phospholipase A1 activity was measured using 10 μL plasma or 5 μL liver explant medium with the EnzChek™ Phospholipase A1 Assay Kit (Thermo Fisher Scientific, #E10219), following the manufacturer’s protocol. A typical assay was carried out at 37°C for 30 min in 96-well black clear-bottom plates. Fluorescence was measured (excitation 482 nm, emission 515 nm) in technical duplicates for each lysate (0–30 min, 37°C) on a Spectra Max ID3 plate reader (Molecular Devices). Relative lipase activity was determined by calculating the linear slope of the curve and subtracting the background (assay buffer only) slope readings^29^.

### Lipase assay in liver homogenates

Frozen liver tissue (80-100 mg) was homogenized in 10 volumes of ice-cold buffer (10 mM Tris-HCl, 1 mM EDTA, 250 mM sucrose, pH 7.5) using 10 strokes with a Dounce homogenizer. Subsequently, 5 μL of the lysates was used to measure lipase activity using EnzChek lipase substrate and phospholipase A1 activity using the EnzChek™ Phospholipase A1 Assay Kit, respectively, as described above.

### Subcellular fractionation

Male wild-type and *Tmed5*⁻/⁻ mice on a C57BL/6J background, aged 24 weeks (n = 4 per group), were used in the ad libitum-fed state. Half of the mice in each group were injected intravenously via the tail vein with heparin (200 U/kg body weight). After 10 minutes, the mice were euthanized, and fresh livers were collected. Livers were rinsed in ice-cold buffer (10 mM Tris-HCl, 1 mM EDTA, 250 mM sucrose, pH 7.5), and 100 mg pieces were homogenized using 10 strokes with a Dounce homogenizer. Cell membrane, nuclei, and unbroken cells were collected by centrifugation at 700g for 10 minutes. The supernatant was centrifuged at 10,000g for 10 minutes to collect mitochondria. The subsequent supernatant was centrifuged at 100,000g for one hour to collect ER-Golgi in the pellets and cytoplasmic protein in the supernatant.

### Liver and adipose tissue explant

For liver tissue explants, the left liver lobe was taken from wild-type and *Tmed5*-/- mice and weighed. The liver was sliced into 2-mm-thick sections using a surgical scalpel and blade. The liver slices were cultured in DMEM supplemented with 1% penicillin/streptomycin and 1% BSA in a humidified chamber at 37°C with 5% CO₂. Following a 3-hour incubation, the conditioned medium was harvested for subsequent Western blot analysis and lipase activity assays. Results were normalized to tissue weight.

For adipose tissue explants, inguinal white adipose tissue was taken and weighed from wild-type and *Tmed5*-/- mice. Fat pads were cut in half and cultured in DMEM supplemented with 1% P/S and 1% BSA, with or without 50 IU/mL heparin, in a humidified chamber at 37°C with 5% CO₂. Following a 3-hour incubation, the conditioned medium was harvested for subsequent Western blot analysis and lipase activity assays. Results were normalized to tissue weight.

### Cell experiments

*Hepatocytes* were isolated by two-step collagenase perfusion and plated on collagen-coated plates ^30^. Cells were suspended in William’s E medium (Lonza Bioscience, Verviers, Belgium) supplemented with 10% (v/v) fetal calf serum, 20 milliunits/mL insulin, 50 nM dexamethasone, 100 units/mL penicillin, 100 g/mL streptomycin, 0.25 g/mL fungizone, and 50 g/mL gentamycin. The next day, cells were incubated in fresh medium supplemented with Wy14643 (5 µM) dissolved in DMSO or DMSO control for 24 hours.

*3T3-L1 preadipocytes* (#CL-173) were obtained from ATCC (Manassas, VA, USA). Cells were cultured in DMEM (Gibco, Life Technologies, Blijswijk, the Netherlands) supplemented with 10% FCS and 1% penicillin/streptomycin (Lonza, Verviers, Belgium) in a humidified chamber at 37°C with 5% CO_2_. During differentiation, 3T3-L1 cells were cultured in 12-well plates until 2 days post-confluency. At 2 days post-confluency, the induction medium was added (0.5mM IBMX, 5μg/mL insulin, 1µM dexamethasone) for 3 days. The induction medium was replaced with insulin medium (0.5 µM insulin). The medium was subsequently changed every 3 days, and no further insulin was added after 6 days.

*HepG2 cells and Hepa 1-6 cells* were cultured in Dulbecco’s modified Eagle medium (DMEM) supplemented with 10% fetal bovine serum, 100 U/mL penicillin and 1000 µg/mL streptomycin (Lonza, Verviers, Belgium) in a humidified chamber at 37°C with 5% CO2.

*siRNA-mediated silencing of Tmed5* was performed using Dharmacon ON-TARGETplus SMARTpool siRNAs diluted in 1× siRNA buffer. Mature 3T3-L1 adipocytes were detached using 0.25% Trypsin-EDTA and replated into 12-well plates at approximately 70% confluence. After 2 hours, when most cells had attached, cells were transfected with 50 nM negative control siRNA or Tmed5-targeting siRNA using 2 µL of Lipofectamine RNAiMAX transfection reagent per well. After 48 hours, the medium was replaced with DMEM supplemented with 1% penicillin-streptomycin and 1% fatty acid-free bovine serum albumin (BSA), with or without 50 IU/mL heparin. Following a 3-hour incubation, media and cell lysates were collected for subsequent analysis of lipase activity.

HepG2 cells were plated at 5× 10^4^ cells per well into 24-well plates and transfected with 25 nm *Tmed5* siRNA and/or 25 nm *Lipc* siRNA using 2 µL per well Lipofectamine RNAiMAX transfection reagent (Thermo Fisher Scientific, #13778075). After 24 hours, the cells were then washed with ice-cold PBS and rinsed in ice-cold buffer (10 mM Tris-HCl, 1 mM EDTA, 250 mM sucrose, pH 7.5), and homogenized using 10 strokes with a Dounce homogenizer. 10 μl of the lysates was used for measuring EnzChek lipase activity.

### Mouse Stromal Vascular Fraction-derived adipocytes

Inguinal white adipose tissue was dissected from wild-type and *Tmed5*-/- mice in an ice-cooled transport medium (DMEM plus 1% fatty acid-free BSA (Sigma-Aldrich). Tissues from 3–5 mice were pooled, minced with scissors, and digested in the collagenase solution (DMEM, 3.2 mM CaCl2, 15 mM Hepes, 0.5% fatty acid-free BSA, 10% FCS, and 1.5 mg/mL collagenase type II (Sigma-Aldrich; C6885)) at 37°C for 30 min. The digested tissue suspensions were then filtered through a 100 μm cell strainer and centrifuged at 1,600 rpm for 10 min at room temperature. The supernatant was removed, and the pellet containing the stromal vascular fraction was re-suspended in erythrocyte lysis buffer (155 mM NH_4_Cl, 12 mM NaHCO_3_, 0.1 mM EDTA) and incubated for 2 min at room temperature. After neutralization, cell mixtures were centrifuged at 1,200 rpm for 5 min. The cells were then re-suspended in complete DMEM medium (DMEM plus 10% FCS and 1% penicillin/streptomycin) and seeded into cell culture flasks to around 90% confluency.

Upon confluency, cells were differentiated as previously described with minor modifications^31^. Briefly, cells were then resuspended and seeded into the desired culture plates at a density of 15,000 cells/cm2 in complete DMEM medium. Two days post-confluence (i.e., day 0), cells were switched to the induction medium (0.5 mM 3-isobutyl-1-methylxanthine (Sigma-Aldrich; I5879), 1 μM dexamethasone (Sigma-Aldrich; D4902), 7 μg/mL insulin (Sigma-Aldrich; I2643), and 1 μM rosiglitazone (Sigma-Aldrich; R2408)). After 3 days, the medium was changed to the insulin medium (complete DMEM medium with 7 μg/mL insulin). Subsequently, the medium was refreshed every 2–3 days. After 10 days of differentiation, cells were switched back to complete DMEM medium for 2–3 days, after which experiments were performed.

*Fatty acid preparation and treatment:* All fatty acid stocks were initially reconstituted in absolute ethanol.

Sub-stocks of fatty acids at 25 mM were prepared in filter-sterilized KOH at 70 mM. Complete DMEM supplemented with fatty acid–free BSA (Sigma-Aldrich) was filter-sterilized and incubated for 30 min with fatty acids to allow fatty acids to bind to BSA. The ratio of BSA to fatty acids was approximately 1:2. Vehicle control treatments only contained an equivalent mixture of ethanol and KOH. During treatment, HepG2 cells were incubated with a 600 µM mixture of oleate and palmitate (2:1, OA:PA) for 24 hours.

### Recombinant adeno-associated viruses (AAVs)

AAVs containing *Tmed5* were generated by Vector Biolabs (Philadelphia, PA) and were used for intravenous injection into mice. In short, mouse *Tmed5* cDNA was inserted into pAAV-ALBp-3iALB, a vector containing a modified albumin promoter flanked by two AAV2-derived inverted terminal repeats. The same amount of AAV2/AAV8 hybrid virus expressing *Gfp* was injected to serve as a control.

### ChIP-seq

ChIP-seq data from mouse liver (GSE113157) were obtained from the Gene Expression Omnibus database^32^. The University of California, Santa Cruz, genome browser^33^ or Integrative Genome Viewer ^34^ was used for visualization.

### RNA isolations and qPCR

Liver tissues and cells were homogenized in TRIzol® (Invitrogen) using the Qiagen TissueLyser II and stainless steel beads. Total RNA was isolated using the RNeasy Micro kit from Qiagen (Venlo, The Netherlands). Subsequently, 500 ng RNA (for whole tissues and cells) was used to synthesize cDNA using iScript cDNA synthesis kit (Bio-Rad Laboratories, Veenendaal, The Netherlands). Messenger RNA levels of *Tmed5* were determined by reverse transcription quantitative PCR using SensiMix (Bioline; GC Biotech) on a CFX384 real-time PCR detection system (Bio-Rad Laboratories). The gene *36b4* was used for normalization. Primers were synthesized by Eurogentec (Seraing, Belgium). Primers were synthesized by Eurogentec (Seraing, Belgium). Primer sequences for *Tmed5* were GCTTTGATAACACATTCAGCACC (forward) and CCACTTTTGCTTAGTCTGGACTT (reverse).

### Microarray analysis

For microarray analysis, RNA was isolated from livers of AAV-*Gfp* and AAV-*Tmed5* mice fed the high-fat diet using TRIzol and the RNeasy Micro kit. RNA integrity and quality were analyzed with RNA 6000 Nano chips on the Agilent 2100 Bioanalyzer (Agilent Technologies). Purified RNA (100 ng) was labeled with the Ambion WT expression kit (Invitrogen) and hybridized to an Affymetrix Mouse Gene 1.1 ST array plate (Affymetrix). Hybridization, washing, and scanning were carried out on an Affymetrix GeneTitan platform, and readouts were processed and analyzed according to the manufacturer’s instructions. Normalized expression estimates were obtained from the raw intensity values by applying the robust multi-array analysis preprocessing algorithm available in the Bioconductor library AffyPLM with default settings^35,36^. Probe sets were defined according to Dai et al.^37^. In this method, probes are assigned to Entrez IDs as a unique gene identifier using the Entrez Gene database, build 37, version 1 (remapped CDF v22). P-values were calculated using an intensity-based moderated T-statistic (IBMT).

### RNA sequencing

RNA sequencing was performed on livers of six 16h-fasted female wild-type and six 16h-fasted female *Tmed5*-/- mice. Total RNA was isolated as stated above. RNA integrity was determined using an Agilent 2100 Bioanalyzer with RNA 6000 microchips (Agilent Technologies). Library construction and RNA sequencing runs on the BGISEQ-500 platform were conducted at Beijing Genomics Institute (BGI, Hong Kong). At BGI, Genomic DNA was removed with two digestions using amplification-grade DNase I (Invitrogen). The RNA was sheared and reverse transcribed using random primers to obtain cDNA, which was used for library construction. The library quality was determined using a Bioanalyzer 2100. Thereafter, the library was used for 100bp paired-end sequencing on the sequencing platform BGISEQ-500 (BGI). All the generated raw sequencing reads were filtered by removing reads with adaptors, reads with more than 10% unknown bases, and low-quality reads. Clean reads were then obtained and stored in FASTQ format.

Pathway analysis using EnrichR was performed on the genes downregulated in *Tmed5*-/- mice at uncorrected P<0.05. Most pathway classification schemes showed strong enrichment for PPAR signaling, fatty acid beta oxidation, and lipid and lipoprotein metabolism, including WikiPathways 2024 Mouse, Bioplanet 2019, Reactome Pathways 2024, and KEGG 2026. For the genes downregulated in *Tmed5*-/- mice at uncorrected P<0.05, a comparative analysis was performed between the effect of TMED5 deficiency and PPARα deficiency, using GSE17863.

### Discovery-based (untargeted) proteomic analysis

Discovery-based proteomics was used to determine relative protein concentrations in the liver lysates and plasma samples. The digestion before the LC-MS analyses was based on the published SP3 digestion protocol^38^. For the SP3 digestion protocol, 10 μg of total protein liver lysate was diluted to a total volume of 25 μL in 100 mM ammonium bicarbonate for the digestion. For the plasma, a total protein concentration of 50 µg/µL was used to obtain the same total protein concentration for the digestion. Reduction was performed by adding 10 μL 10 mM dithiothreitol and incubation for 30 min at 57 °C. Alkylation was done with 10 μL of 30 mM iodoacetamide for 30 min at room temperature under aluminium foil. The proteins were bound to 10 μL of prewashed beads (1:1 mix of hydrophilic and hydrophobic Cytiva SeraMag beads, Fisher Scientific), and the samples were diluted to 50% acetonitrile with 55 μL acetonitrile. After removal of the acetonitrile, the beads were washed twice with 200 μL 80% v/v ethanol, once with 180 μL acetonitrile, and resuspended in 40 μL 2.5 ng/μL trypsin (V5111 sequencing grade modified trypsin, Promega) for overnight digestion at 37 °C. The digestion was stopped by addition of 5 μL 10 % v/v formic acid. The samples were diluted with 0.1% v/v formic acid to 50 ng/μL total protein starting material.

The discovery mass spectrometric analyses were performed on a quadrupole Orbitrap mass spectrometer equipped with a nano-electrospray ion source (Orbitrap Exploris 480, Thermo Scientific). Chromatographic separation of the peptides was performed by liquid chromatography (LC) on a Evosep system (Evosep One, Evosep) using a nano-LC column (EV1137 Performance column 15 cm x 150 µm, 1.5 µm, Evosep; buffer A: 0.1% v/v formic acid, dissolved in milliQ-H2O, buffer B: 0.1% v/v formic acid, dissolved in acetonitrile). Twenty microliters of the diluted digests (equivalent to 1 μg total protein starting material) were injected and separated using the 30SPD workflow (Evosep). The mass spectrometer was operated in positive ion mode and data-independent acquisition mode (DIA) using isolation windows of 16 m/z with a precursor mass range of 400-1000, switching the FAIMS between CV-45V and -60V with three scheduled MS1 scans during each screening of the precursor mass range.

Raw LC-MS data were processed with Spectronaut (v20.1.250624, Biognosys) with the standard settings of the directDIA workflow except that quantification was performed on MS1 with a mouse SwissProt database (www.uniprot.org, 17141 entries). For the relative quantification of plasma proteins, local normalization was applied. Statistical analysis was performed using Welch’s t-test with Benjamini–Hochberg FDR correction without applying imputation.

### Flow cytometry

Fixed HepG2 cells were stained for neutral lipids using HCS LipidTox Green Neutral Lipid Stain (1:1000, Invitrogen) for 30 min at room temperature. Data acquisition and quantitative analysis were performed using the Cytoplex system and Cytoexpert software (Beckman Coulter).

### Cellular triglyceride content

HepG2 cells were treated with siRNAs for 24 hours, then incubated with DMEM 3% BSA and/or a mixture of oleate and palmitate (ratio 2:1, total concentration 600 μM) for 8, 16, or 24 hours, respectively. Cells were washed twice with PBS and frozen in 25mM Tris/HCL, 1mM EDTA, pH 7.5. The plates were thawed, and a mixture of 4:1 tertiary butanol: methanol was added to the cells, followed by an incubation of 10 minutes on a shaking platform. Plates were left to evaporate on a hot plate at 50 ℃. Next, 300 μL of triglyceride liquicolor reagent (Human Diagnostic) was added to the cells and incubated for 10 minutes while shaking. 100 μL was transferred to a 96-well plate, and absorbance was measured at 500 nM. A calibration curve of a standard solution was used to determine the cellular triglyceride content. The triglyceride content relative to protein content was then calculated. For protein quantification, the Pierce BCA kit (Thermofisher Scientific) was used according to the manufacturer’s protocol.

### Protein isolations and western blot

Tissue samples and cells were lysed in a RIPA Lysis and Extraction Buffer (25 mM Tris-HCl pH 7.4, 150 mM NaCl, 1 mM EDTA, 1% NP-40 and 5% glycerol; Thermofisher Scientific) with protease and phosphatase inhibitors (Roche). Following homogenization, lysates were placed on ice for 30 min and centrifuged 2–3 times at 13,000 rpm for 10 min at 4°C to remove fat and cell debris. Protein concentration was determined using a Pierce BCA kit (Thermofisher Scientific), and equal amounts of protein were diluted with 4× Laemmli sample buffer. Protein lysates were loaded on an 8–16% gradient Criterion gel (Bio-Rad) and separated by SDS-PAGE. Proteins were transferred to a PVDF membrane by means of a Transblot Turbo System (Bio-Rad). Membranes were probed with antibodies against TMED5 (1:2000, Boster Biological Technology, #A12319-1), HSP90 (1:5000, Cell Signaling Technology, #4874), LPL (goat anti-mouse, 1:5,000)^39^, LIPC (1:250, rabbit anti-mouse, custom-generated by Eurogentec), and ANGPTL4 (rabbit anti-mouse 1:2,000, #742, homemade). Secondary antibodies were rabbit anti-goat (1:5,000;Sigma-Aldrich, #AP106P), and goat anti-rabbit (1:5,000; Sigma-Aldrich, #AP187P). Blocking and incubations with primary and secondary antibodies were done in Tris-buffered saline, pH 7.5, with 0.1% Tween-20 (TBS-T) and 5% (w/v) skimmed milk. In between, membranes were washed in TBS-T. Primary antibodies were applied overnight at 4°C, and secondary antibody was applied for 1 hour at room temperature. Blots were visualized using the ChemiDoc MP system (Bio-Rad) and Clarity ECL substrate (Bio-Rad).

Glycosylation of LPL and LIPC was assessed by Western blotting following treatment with endoglycosidase H (Endo H). Protein samples (10-20 μg) were digested with Endo H (New England Biolabs) according to the manufacturer’s instructions and subsequently analyzed by Western blotting.

### Plasma analysis

Plasma concentrations of non-esterified fatty acids (Instruchemie), triglycerides (Instruchemie), glucose (Sopachem), cholesterol (Instruchemie), and glycerol (Instruchemie) were determined following the manufacturers’ instructions.

### Hepatic triglycerides

Liver pieces of ∼50 mg were homogenized using an Ultra-Turrax polytron to a 2% homogenate (m/v) containing 10 mM Tris-HCl, 1 mM EDTA, 250 mM sucrose, pH 7.5. Liver triglyceride levels were determined using a commercially available kit from Instruchemie (Delfzijl, The Netherlands).

### Statistical Analysis

Data are presented as mean ± SEM. Statistical analysis was carried out in GraphPad using Student’s T-test or two-way ANOVA followed by Šídák’s multiple comparisons test. P < 0.05 was considered statistically significant.

## RESULTS

### TMED5 expression in the liver is regulated by PPARα

Most PPARα-induced genes are involved in hepatic lipid metabolism. Accordingly, we used transcriptional regulation by PPARα to screen for novel genes that might be implicated in hepatic lipid metabolism. We performed separate screens for PPARα-dependent genes in human liver cells and mouse liver, using datasets previously generated by us and others. For human liver cells, three transcriptome datasets were analyzed, including human precision-cut liver slices treated with the PPARα-agonist Wy14643^40^, human HepaRG hepatoma cells treated with the PPARα-agonist GW7647^41^, and human primary hepatocytes treated with GW7647^42^ (Fig 1A). Statistical analysis revealed that 113 genes were significantly upregulated by Wy14643 in the liver slices (FDR q value<0.001), 53 genes by GW7647 in the HepaRG cells, and 90 by GW7647 in the primary human hepatocytes (Fig 1A). Eleven genes were commonly induced by PPARα activation in the three human liver model systems, which included many well-known PPARα target genes such as *PLIN2*, *ANGPTL4*, *CPT1A*, *PDK4*, *ACAA2* and *ACADVL* (Fig 1B).

**Figure 1.**
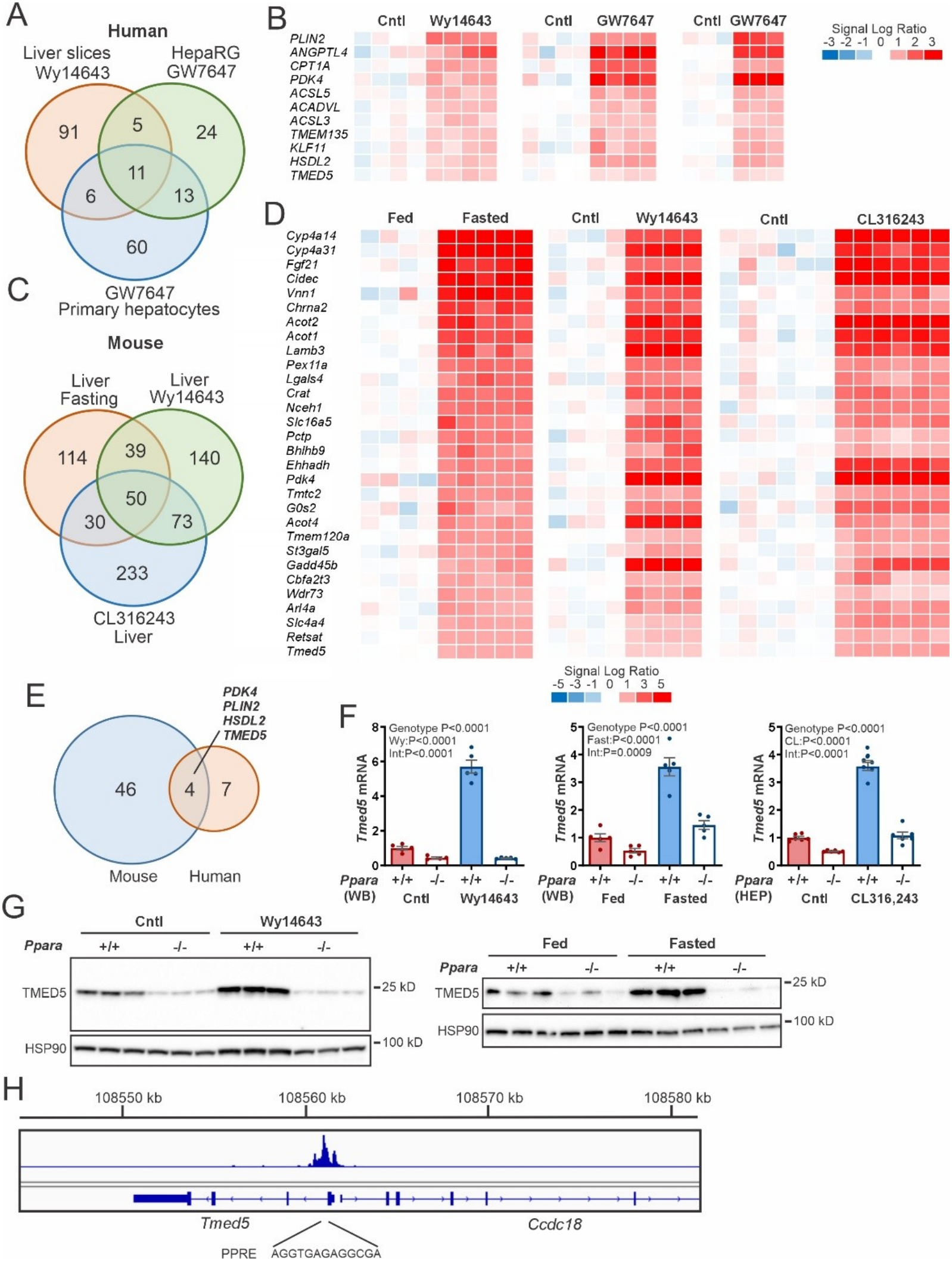
Hepatic TMED5 expression is regulated by PPARα. A) Venn diagram showing the number of overlapping genes significantly induced (FDR q value<0.001) by Wy14643 in human liver slices (100 μM, 24h, GSE71731), by GW7647 in human HepaRG cells (1 μM, 24h, GSE124053), and by GW7647 in human primary hepatocytes (1 μM, 24h, GSE53399). B) Heatmap showing gene expression changes of the 11 genes commonly induced by GW7647/Wy14643 in the 3 model systems. C) Venn diagram showing the number of overlapping genes significantly induced (FDR q value<0.001, fold-change>2) in mouse liver by fasting (24h, GSE17863), Wy14643 (single dose, 4 mg/mouse, GSE8396), and CL316243 (single dose, 3 mg/kg body weight, GSE165558). D) Heatmap showing gene expression changes of the top 30 genes of the 50 genes commonly induced by fasting, Wy14643, and CL316243 in mouse liver. E) Overlap between the 11 genes commonly induced by GW7647/Wy14643 in the human liver model systems and the 50 genes commonly induced by fasting, Wy14643, and CL316243 in mouse liver. F) *Tmed5* mRNA in livers of wild-type and whole-body (WB) or hepatocyte-specific (HEP) *Ppara*-/- mice treated with Wy14643 for 5 days (0.1% in food), fasted for 24 hours, or given a single oral dose of CL316243 (3 mg/kg body weight). N = 4-6/group. G) TMED5 protein in livers of wild-type and *Ppara*-/- mice treated with Wy14643 for 5 days (0.1% in food) or fasted for 24 hours. H) Screenshot of the mouse *Tmed5* locus showing the ChIP-seq profile of PPARα in mouse liver. The presence of a conserved PPRE at the start of intron 1 is illustrated. Error bars represent SE. Data were analyzed using two-way ANOVA.

Similarly, using datasets previously generated by us and others, we screened for novel genes regulated by PPARα in mouse liver by selecting genes commonly regulated by Wy14643^43^, 24-hour fasting^44^, and the β3-adrenergic agonist CL361243^45^. Fasting is well known to activate PPARα in the liver, while CL316243 activates adipose tissue lipolysis and thereby raises plasma NEFA levels, which activate PPARα in the liver. 302 genes were significantly upregulated in mouse liver by Wy14643, 233 genes by fasting, and 386 by CL316243 (FDR q value<0.001, FC>2) (Fig 1C). Fifty genes were commonly induced by the three modes of *in vivo* PPARα activation, which included many well-known PPARα target genes such as *Fgf21*, *Vnn1*, *Cidec*, *Ehhadh*, and *Acot1* (Fig 1D). Between the 11 and 50 genes identified in the human and mouse screens, respectively, 4 genes overlapped, which included the established PPARα targets *PLIN2*, *PDK4*, and *HSDL2*, as well as *TMED5* (Fig 1E).

In whole-body and hepatocyte-specific PPARα null mice, the induction of *Tmed5* by Wy14643, fasting, and CL316243 was shown to be dependent on PPARα (Fig 1F). The PPARα-dependent induction of TMED5 by Wy14643 and fasting was confirmed at the protein level (Fig 1G). Since PPARs activate gene expression by binding to specific DNA elements near target genes, ChIP-seq data from mouse liver were analyzed to detect possible binding sites for PPARα in the *Tmed5* promoter region (Fig 1H)^32^. A prominent PPARα binding site was found around the transcriptional start site and at the start of the first intron of the mouse *Tmed5* gene. Collectively, these data show that *TMED5* is a target gene of PPARα in mouse and human liver cells and is upregulated during fasting in mice.

### Connection between TMED5 and protein processing/transport

TMED5 is predicted to be a 23.4 kD single-pass transmembrane protein after removal of the signal peptide. It is part of a family of proteins suggested to transport proteins from the ER to the Golgi. Basic cellular fractionation experiments in mouse hepatoma Hepa 1-6 cells showed that TMED5 is in the membrane fraction (Sup Fig 1A). In silico subcellular localization analysis confirmed localization of TMED5 to the ER-Golgi interface https://organelles.sf.czbiohub.org/Subcellular_UMAP (Sub Fig 1B). This is in line with previous data showing that TMED5 localized to the ERGIC and cis Golgi ^22,46^. Online expression correlation analysis (https://correlationanalyzer.bishop-lab.com/) indicated that, across tissues, *TMED5* expression correlated most strongly with genes involved in ER protein processing/transport and ER-associated degradation, such as *SPCS3*, *TMED7*, *TRAM1*, *DERL1*, *TMED2*, *TMED10*, and *SEL1L* (Sup Fig 2A). Similarly, across multiple human liver samples, *TMED5* mRNA levels were most highly correlated with other ER-Golgi proteins (including other TMED members) (Sup Fig 2B). Pathway analysis of the 50 genes most strongly correlated with *TMED5* across tissues and in human liver revealed significant enrichment of pathways involved in asparagine N-linked glycosylation, ER-to-Golgi anterograde transport, and membrane trafficking (Sup Fig 2C, D). The strong correlation between *TMED5* and *TMED2* mRNA suggests common regulation and possible co-dependence (Sup Fig 2E).

#### Whole-body TMED5 deficiency is associated with elevated plasma cholesterol and triglyceride levels

In mice, TMED5 protein levels were highest in the liver, followed by brown and white adipose tissue (Fig 2A). To investigate the functional role of TMED5, we generated mice deficient in TMED5. Our strategy effectively deleted TMED5 protein from the liver of male and female mice (Fig 2B). Since TMED5 levels increase during fasting, we initially studied the effect of TMED5 deficiency in fed and 16h-fasted mice and included both sexes. TMED5 deficiency did not influence the growth of the mice; body weights of the *Tmed5*-/- mice were similar to those of wild-type mice in the fed and fasted states and in both sexes (Sup Fig 3A).

**Figure 2.**
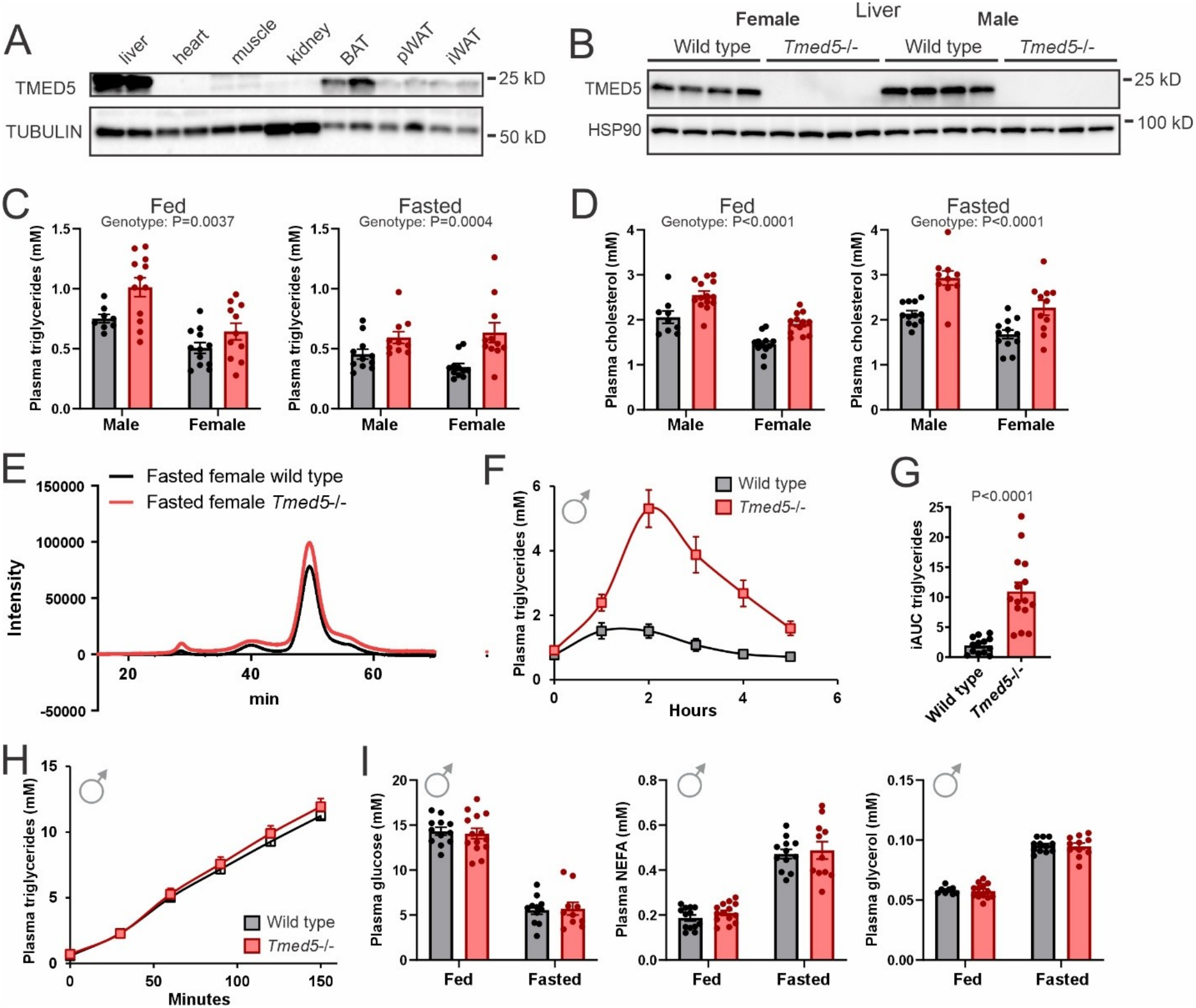
TMED5 deficiency increases plasma cholesterol and triglyceride levels. A) TMED5 protein levels across various mouse tissues. Tubulin was used as a loading control. B) TMED5 protein levels in livers of male and female wild-type and *Tmed5*-/- mice. Plasma triglycerides (D) and cholesterol (E) in male and female wild-type and *Tmed5*-/- mice in fed and 16h-fasted states. N=9-14/group. F) Lipoprotein profiling of pooled plasma of female 16h-fasted wild-type and *Tmed5*-/- mice. Fractions were analyzed for cholesterol. G) Plasma triglycerides in 24h-fasted male wild-type and *Tmed5*-/- mice after oral dosing with olive oil. N=13-15/group. H) The incremental area under the curve was calculated using the trapezoidal rule. I) VLDL production test (N = 12/group). Male mice were fasted for 24h, followed by intravenous injection of tyloxapol (500 mg/kg body weight; 15% in PBS) and subsequent blood draws via tail tip incision. J) Plasma glucose, NEFA, and glycerol levels in fed and 16h-fasted male wild-type and *Tmed5*-/- mice. Data were analyzed using two-way ANOVA or Student’s t-test. Only the statistical significance of the genotype effect is indicated.

To investigate the metabolic impact of TMED5 deficiency, we measured several basic plasma metabolic parameters. Remarkably, plasma triglyceride (Fig 2C) and cholesterol (Fig 2D) levels were significantly elevated in the male and female *Tmed5*-/- mice compared to wild-type mice, both in the fed and fasted states, with relative increases ranging from 27-82% for triglycerides and 24-37% for cholesterol. Due to the similarity in plasma lipid phenotype between male and female *Tmed5*-/- mice, subsequent studies were done in either male or female mice. Lipoprotein profiling using FPLC confirmed modestly elevated cholesterol levels across the LDL and HDL fractions in the *Tmed5*-/- mice (Fig 2E). Besides elevated fasting triglyceride levels, *Tmed5*-/- mice exhibited markedly elevated post-prandial triglyceride excursions after an oral lipid load (Fig 2F,G). By contrast, hepatic triglyceride secretion was not different between wild-type and *Tmed5*-/- mice (Fig 2H), suggesting that the hypertriglyceridemia is due to decreased plasma triglyceride clearance. Plasma glucose, NEFA, and glycerol levels were not significantly different between wild-type and *Tmed5*-/- mice (Fig 2I, Sup Fig 3B).

Since we used a whole-body knockout of TMED5, it is unclear if the changes in plasma lipids are explained by the deficiency of TMED5 in the liver or elsewhere. To determine the role of hepatocyte-derived TMED5 in the regulation of plasma lipid levels, hepatic TMED5 levels in the female *Tmed5*-/- mice were restored to wild-type levels using AAV-*Tmed5* (Fig 3A). Intriguingly, whereas the restoration of hepatic TMED5 in the *Tmed5*-/- mice normalized plasma cholesterol to wild-type levels (Fig 3B), it did not significantly affect plasma triglyceride levels (Fig 3C). Lipoprotein profiling confirmed the complete normalization of plasma HDL-cholesterol (Fig 3D), but only partial normalization of triglycerides by the rescue of TMED5 (Fig 3E). These data suggest that the increase in plasma cholesterol in the *Tmed5*-/- mice is mediated by loss of TMED5 in the liver. In contrast, the increase in plasma triglycerides must be (partly) mediated by TMED5 in extra-hepatic tissues.

**Figure 3.**
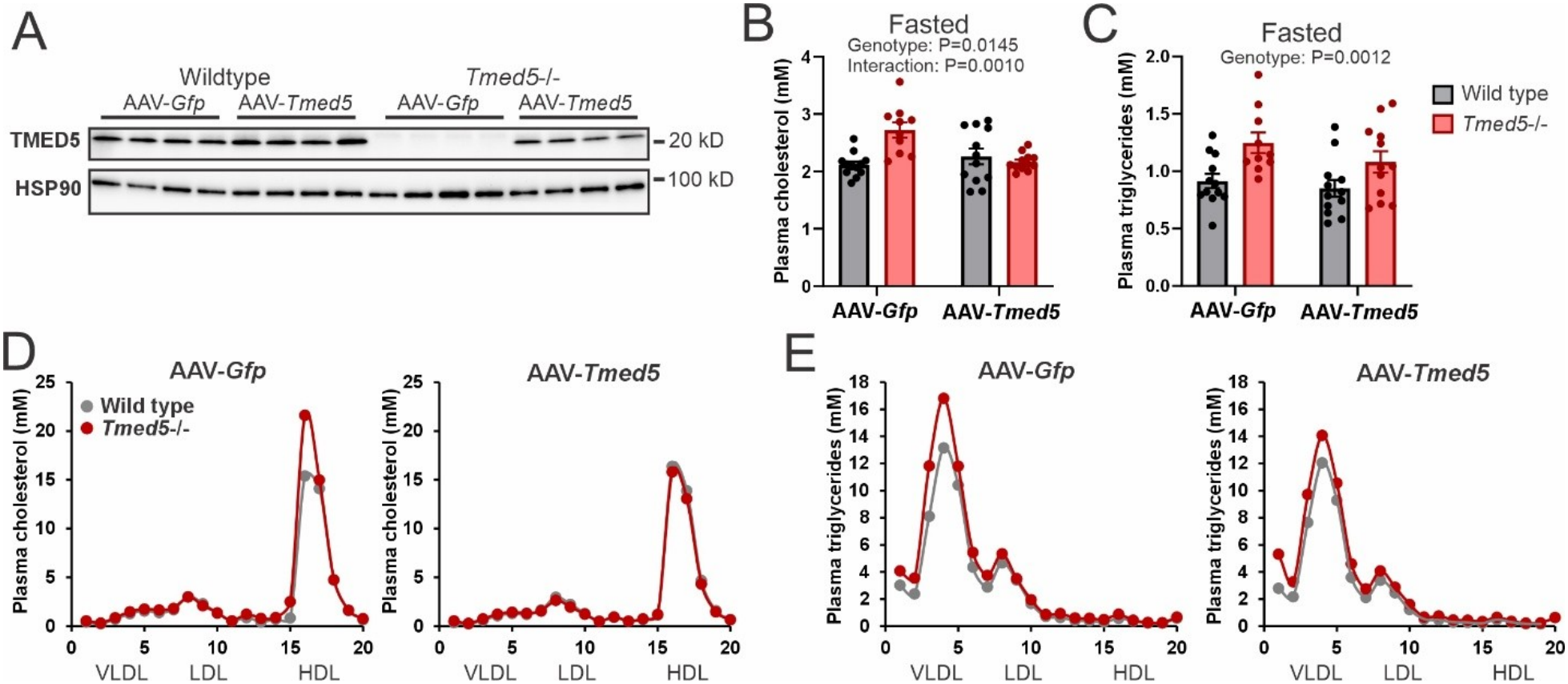
Restoration of hepatic TMED5 levels in *Tmed5*-/- mice normalizes plasma cholesterol but not triglyceride levels. A) TMED5 protein levels in livers of female wild-type and *Tmed*5-/- mice injected with AAV-*Gfp* or AAV-*Tmed5*. Plasma cholesterol (B) and triglycerides (C) in plasma of female wild-type and *Tmed5*-/- mice injected with AAV-*Gfp* or AAV-*Tmed5*. N=11-12/group. D, E) Lipoprotein profiling of pooled plasma of female wild-type and *Tmed5*-/- mice injected with AAV-*Gfp* or AAV-*Tmed5*. Data were analyzed using two-way ANOVA. Only the statistical significance of the genotype and interaction effects is indicated.

Notably, AAV-*Tmed5* administration in wild-type mice, which led to profound TMED5 induction (Sup Fig 4A,B), did not affect plasma triglyceride or cholesterol levels, either after 11 weeks of high-fat diet (Sup Fig 4C) or 24 hours of fasting (Sup Fig 4D). Moreover, AAV-*Tmed5* administration in wild-type mice did not influence other metabolic parameters, including plasma glucose, NEFA, and β-hydroxybutyrate (Sup Fig 4E,F), as well as weights of adipose depots (Sup Fig 4G), liver triglyceride content (Sup Fig 4H), or liver transcriptome (Sup Fig 4I). Hence, elevating TMED5 above wild-type levels does not seem to impact basic lipid metabolic parameters or hepatic gene expression.

**Figure 4.**
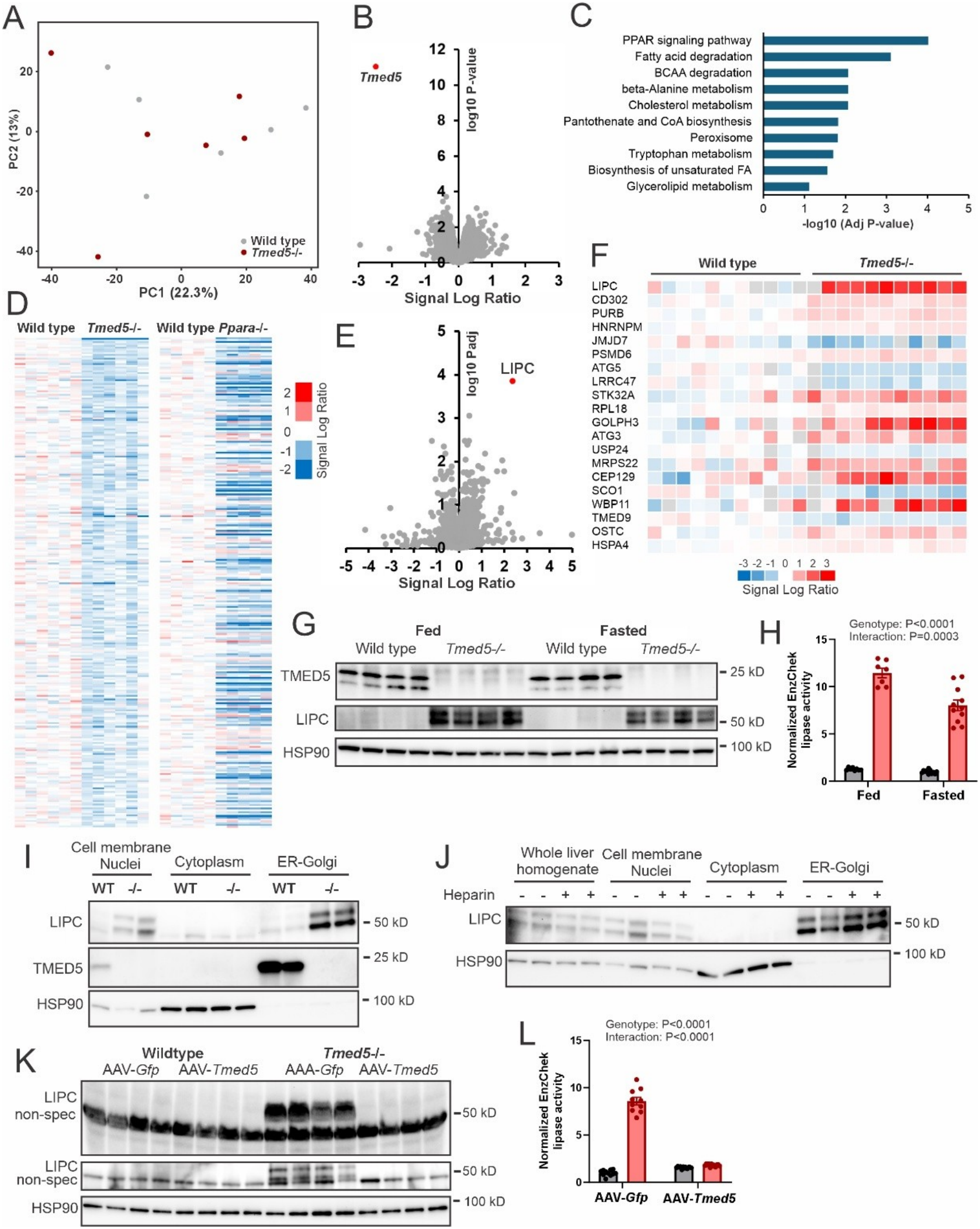
TMED5 deficiency is associated with increased hepatic levels of LIPC. A) Principal Component Analysis on transcriptome data from female 16h-fasted wild-type and *Tmed5*-/- mice. N=6/group. B) Volcano plot of transcriptome data. C) EnrichR pathway (KEGG 2021) analysis of genes significantly downregulated in female 16h-fasted *Tmed5*-/- compared to wild-type mice (P<0.05). D) Heatmap showing expression changes of the genes significantly downregulated in female 16h-fasted *Tmed5*-/- compared to wild-type mice (P<0.05). The corresponding gene expression changes in male 24h-fasted *Ppara*-/- mice compared to wild-type mice are shown. E) Volcano plot of proteomics analysis on the livers of female 16h-fasted wild-type and *Tmed5*-/- mice. F) Heatmap showing the relative abundance of the top 20 most significantly changed proteins ranked by P-value. G) TMED5 and LIPC protein levels in livers of fed and 16h-fasted female wild-type and *Tmed5*-/- mice. HSP90 was used as a loading control. H) EnzChek lipase activity in liver homogenates of female wild-type and *Tmed5*-/- mice in fed and 16h-fasted states. N=7-12/group. I) LIPC protein levels in different subcellular fractions of livers of male wild-type and *Tmed5*-/- mice. TMED5 and HSP90 were used as ER/Golgi and cytosolic markers, respectively. J) LIPC protein levels in different subcellular fractions of livers of male *Tmed5*-/- mice injected with heparin or PBS. K) LIPC protein levels in livers of female wild-type and *Tmed5*-/- mice injected with AAV-*Gfp* or AAV-*Tmed5*. L) EnzChek lipase activity in female wild-type and *Tmed5*-/- mice injected with AAV-*Gfp* or AAV-*Tmed5.* N=10-12/group. Data were analyzed statistically using two-way ANOVA. Only the statistical significance of the genotype and interaction effects are indicated.

To identify the potential mechanism for the elevated plasma lipids in *Tmed5*-/- mice, we performed transcriptomic analysis on livers of fasted wild-type and *Tmed5*-/- mice. Principal component analysis did not separate the wild-type and *Tmed5*-/- livers (Fig 4A), suggesting that the overall differences in gene expression were relatively minor. The latter notion was confirmed by a Volcano plot (Fig 4B). The only gene meeting the Benjamini-Hochberg FDR threshold (FDR P value <0.01) was *Tmed5*. Interestingly, pathway analysis showed a downregulation of pathways related to PPAR signaling, fatty acid degradation, and other lipid metabolic pathways controlled by PPARα (Fig 4C). Further analysis of the genes mildly downregulated by *Tmed5*-/- during fasting indicated that most of them were also downregulated by PPARα deficiency during fasting (Fig 4D). These data indicate that TMED5 deficiency modestly affects hepatic gene expression in a manner consistent with reduced PPARα-dependent gene regulation, further hinting at a role for TMED5 in hepatic lipid metabolism.

Based on the predicted role of TMED5 as a cargo receptor that regulates the transport of secretory proteins between the ER and Golgi, we hypothesized that TMED5 deficiency might interfere with the secretion of a protein involved in controlling plasma lipid levels. To examine this further, we performed a proteomics analysis on liver from fasted wild-type and *Tmed5*-/- mice. Out of 2974 proteins analyzed, 61 proteins met the Benjamini-Hochberg FDR threshold (FDR P value <0.05). Strikingly, *Tmed5*-/- mice showed markedly increased hepatic levels of LIPC, aka hepatic lipase (Fig 4E,F). Hepatic lipase is a liver-specific triglyceride and phospholipid lipase that impacts plasma lipid levels by regulating lipoprotein remodeling and clearance. None of the other top-regulated proteins in *Tmed5*-/- livers had a clear link to lipid metabolism. Western blotting using a newly developed antibody against LIPC confirmed a dramatic increase in hepatic LIPC in the *Tmed5*-/- mice (Fig 4G). Depending on the electrophoresis conditions and consistent with previous studies^47,48^, LIPC migrated as a doublet. Accumulation of LIPC in the *Tmed5*-/- livers was accompanied by marked elevation of lipase activity in liver homogenates (Fig 4H). Subcellular fractionation of the liver showed the absence of LIPC in the cytoplasm and only small amounts of LIPC in the fraction containing the cell membrane (Fig 4I). In contrast, LIPC was highly abundant in the ER/Golgi fraction of *Tmed5*-/- livers. Heparin injection prior to harvesting the liver, which is expected to release LIPC on the cell surface, did not substantially influence LIPC content in the various fractions (Fig 4J). LIPC accumulation (Fig 4K) and elevated lipase activity (Fig 4L) in livers of *Tmed5*-/- mice were fully normalized by restoring hepatic TMED5 levels. Taken together, these data show that TMED5 deficiency causes the accumulation of LIPC mainly in the ER/Golgi.

Both LIPC and LPL are glycosylated in the ER by the transfer of oligosaccharide chains high in mannose residues^47–50^. During translocation to the Golgi, the high-mannose oligosaccharides are replaced by more complex oligosaccharides. Because the enzyme endonuclease H (EndoH) cleaves high-mannose but not complex oligosaccharides, EndoH sensitivity can distinguish between immature and mature LIPC and LPL^47–50^. We successfully applied EndoH treatment to wild-type and *Tmed5*-/- livers to visualize different glycosylated forms of LIPC. Despite the LIPC being faint in the wild-type livers, it is possible to distinguish three LIPC glycoforms after EndoH treatment (Fig 5A). Interestingly, only the bottom two LIPC glycoforms accumulate in *Tmed5*-/- livers. These data demonstrate that TMED5 deficiency causes the hepatic accumulation of two major glycoforms of LIPC, suggesting that TMED5 deficiency might interfere with the secretion of LIPC. To verify this notion, we measured the lipase activity in the blood plasma (pre-heparin plasma), which has been shown to reflect LIPC activity^51,52^. Surprisingly, pre-heparin plasma lipase activity was significantly higher in *Tmed5*-/- mice than in wild-type mice, irrespective of whether we used EnzChek lipase substrate or hyperlipidemic plasma as substrate (Fig 5B,5C). Furthermore, the medium of liver explants from *Tmed5*-/- mice showed markedly elevated lipase activity (Fig 5D) and LIPC protein (Fig 5E) levels, suggesting elevated hepatic LIPC secretion. In contrast, pre-heparin plasma phospholipase activity, reflecting LIPC phospholipase activity^29,53^, as well as phospholipase activity in the medium of liver explants, was significantly reduced in *Tmed5*-/- mice (Fig 5F,G). Interestingly, treatment of liver explant medium with endoH revealed different LIPC bands in wild-type and *Tmed5*-/- mice, suggesting that TMED5 deficiency alters the types of LIPC glycoforms secreted (Fig 5H). Because glycosylation of LIPC is not required for its triglyceride lipase activity^49,54–56^, our findings align with a scenario in which TMED5 deficiency leads to impaired glycomaturation of LIPC, causing the hepatic accumulation and elevated secretion of an immature LIPC glycoform(s) that has full LIPC triglyceride lipase activity but decreased LIPC phospholipase activity. Our data thus suggest a key role of TMED5 in the glycomaturation of LIPC. Interestingly, post-heparin plasma phospholipase activity, which, unlike pre-heparin plasma, mostly reflects endothelial lipase (LIPG) phospholipase activity^29^, was similar in wild-type and *Tmed5*-/- mice (Sup Fig 5A). The reduced plasma LIPC phospholipase activity may account for the elevated plasma HDL cholesterol levels in *Tmed5*-/- mice ^57,58^. However, it cannot account for the elevated plasma triglycerides and reduced liver triglyceride content in *Tmed5*-/- mice.

**Figure 5.**
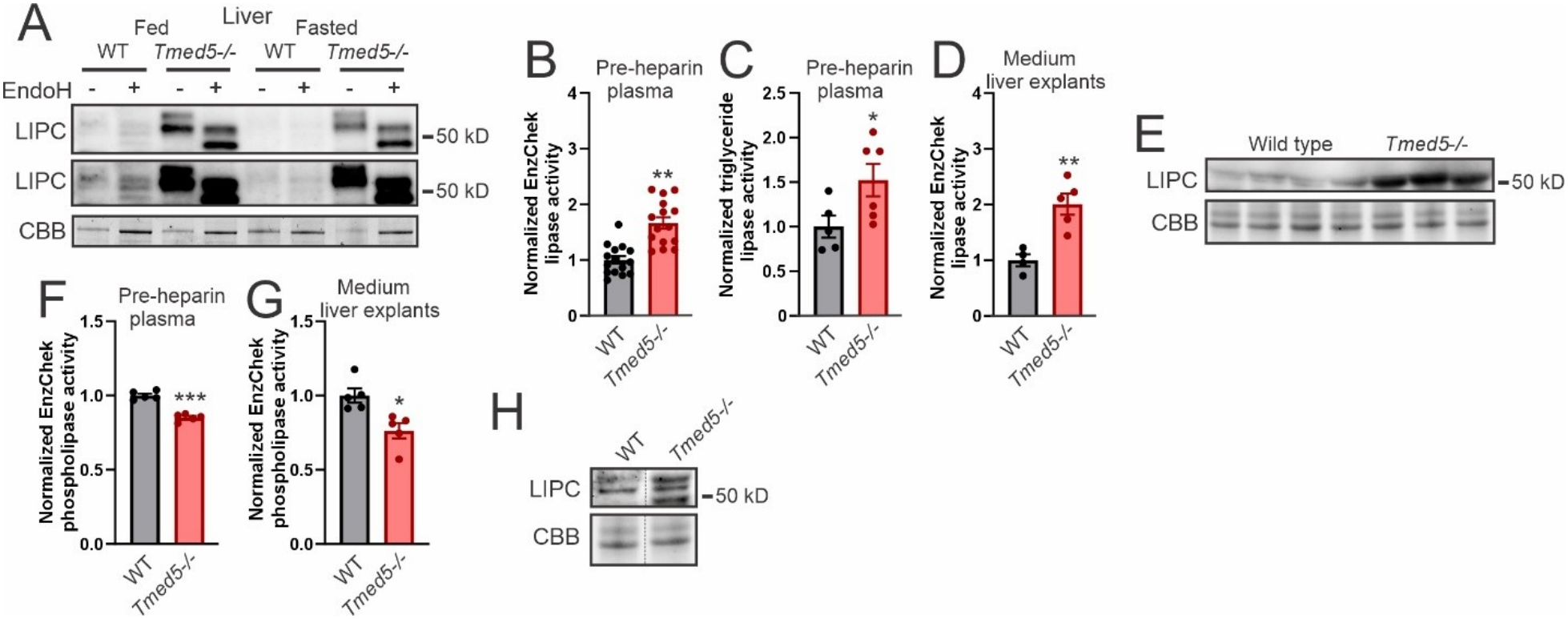
TMED5 deficiency is associated with increased hepatic levels and secretion of a specific glycoform of LIPC. A) LIPC protein levels in livers of fed and 16h-fasted female wild-type and *Tmed5*-/- mice. Endonuclease H was used to distinguish different LIPC glycoforms. Pre-heparin plasma lipase activity in wild-type and *Tmed*5-/- mice using EnzChek lipase substrate (B) or hyperlipidemic plasma (C). D) EnzChek lipase activity in the medium of liver explants of wild-type and *Tmed5*-/- mice. E) LIPC protein levels in the medium of liver explants of wild-type and *Tmed5*-/- mice. F) Pre-heparin plasma phospholipase activity in wild-type and *Tmed*5-/- mice using EnzChek phospholipase substrate. G) EnzChek phospholipase activity in the medium of liver explants of wild-type and *Tmed5*-/- mice. H) LIPC protein levels in the medium of liver explants of wild-type and *Tmed5*-/- mice. Endonuclease H was used to distinguish different LIPC glycoforms. The grey dotted line indicates that lanes were not adjacent but pasted from different sections of the blot. Data were analyzed using Student’s t-test. *, P<0.05; **, P<0.01; *** P<0.001. CBB, Coomassie Brilliant Blue.

Previously, enforced expression of LIPC in the ER in McArdle RH7777 hepatocytes reduced cellular triglyceride accumulation, possibly due to LIPC-catalyzed hydrolysis of *de novo* formed diglycerides, triglycerides and glycerophospholipids within the ER^59^. In this context, we examined the liver composition in *Tmed5*-/- mice. Liver dry weight percentage was reduced in *Tmed5*-/- liver, whereas liver protein content was unchanged (Sup Fig 5B). In line with the lower dry weight percentage, liver triglyceride content was significantly lower in *Tmed5*-/- mice in the fasted state in both sexes (Sup Fig 5C), which might be due to the markedly elevated lipase activity in liver homogenates (Fig 4H). Compared to wild-type mice, *Tmed5*-/- male and female mice also had lower liver weights in the fasted state (Sup Fig 5D), concurrent with lower triglyceride content. Oil Red O staining supported a modest decrease in hepatic lipid accumulation in fasted *Tmed5*-/- compared to wild-type mice (Sup Fig 5E). Consistent with these data, siRNA-mediated TMED5 silencing in primary mouse hepatocytes and HepG2 cells reduced triglyceride storage induced by an oleate and palmitate mixture (Sup Fig 5F,G). TMED5 silencing in HepG2 cells also increased lipase activity, which was largely abolished by LIPC silencing (Sup Fig 5H). In contrast to the lower hepatic triglycerides, hepatic cholesterol content was not significantly different between wild-type and *Tmed5*-/- mice in both sexes (Sup Fig 5I). These data indicate that TMED5 deficiency lowers triglyceride levels in mouse liver and hepatocytes, possibly via the intracellular accumulation of LIPC and associated elevated intracellular lipase activity.

### Regulation of LPL maturation and secretion by TMED5

Our data suggest that the increase in plasma triglycerides in *Tmed5*-/- mice is likely (partly) mediated by TMED5 in extra-hepatic tissues. Adipose tissue is an obvious candidate due to the high abundance of TMED5 and its importance in plasma triglyceride clearance. To study the role and regulation of TMED5 *in vitro*, we used 3T3-L1 adipocytes, which exhibit a gradual increase in TMED5 levels during their differentiation (Sup Fig 6A). In 3T3-L1 adipocytes, *Tmed5* mRNA was induced by the PPARγ agonist rosiglitazone (Sup Fig 6B). ChIP-Seq data from 3T3-L1 adipocytes, primary mouse adipocytes, and mouse adipose tissue showed that PPARγ binds to the same site in the *Tmed5* promoter region as PPARα (Sup Fig 6C). This site was also bound by PPARγ in human MADS adipocytes (Sup Fig 6D). These data indicate that TMED5 is abundant in adipocytes, is induced during adipocyte differentiation, and that *Tmed5* mRNA is regulated by PPARγ.

Since LIPC is structurally and functionally similar to LPL and processing of both proteins requires LMF1, we hypothesized that TMED5 may also regulate LPL. Specifically, we hypothesized that the elevated plasma triglycerides in the *Tmed5*-/- mice may be caused by the dysregulation of LPL by TMED5. Similar to LIPC in the liver, the levels of LPL in the adipose tissue were markedly elevated in the *Tmed5*-/- compared to wild-type mice in fed and fasted states (Fig 6A), and in females and males (Sup Fig 6E). Unlike LIPC in the liver, the accumulation of LPL in adipose tissue of *Tmed5*-/-mice was not normalized by the restoration of hepatic TMED5 levels (Fig 6B). As previously shown^60^, in adipose tissue of fed wild-type mice, LPL was mainly present as EndoH-resistant LPL-R, representing mature Golgi-resident LPL containing N-linked glycans that have been processed into complex-type structures. In contrast, in adipose tissue of fasted mice, LPL was very weakly present and mostly as EndoH-sensitive LPL-S, representing the immature ER-resident LPL containing high-mannose N-linked glycans, characteristic of proteins in the ER and early Golgi (Fig 6C). Remarkably, in the fed and fasted states, TMED5 deficiency was associated with marked elevation of LPL-S (Fig 6C). This is distinct from ANGPTL4 deficiency, which causes a specific increase in LPL-R (Fig 6D). Matching the adipose tissue data, LPL levels were elevated in cultured stromal vascular fraction (SVF)-derived *Tmed5*-/- adipocytes compared to wild-type adipocytes (Fig 6E), concurrent with a significant increase in adipocyte lipase activity (Fig 6F). The increase in lipase activity was smaller than the increase in LPL protein content, suggesting a decrease in specific LPL activity. Inhibiting N-linked glycosylation using tunicamycin, which, as expected, increased LPL levels and altered LPL migration, abolished the differences in LPL levels between wild-type and *Tmed5*-/- adipocytes, suggesting that TMED5 acts downstream of initial N-glycosylation of LPL (Fig 6G). Similarly, inhibiting the ER α-glucosidases-mediated removal of terminal glucose residues from N-linked glycans using castanospermin had a similar effect, suggesting that TMED5 acts downstream of glucose trimming of LPL (Fig 6H). The LPL accumulating in *Tmed5*-/- adipocytes and after castanospermin treatment represented LPL-S (Fig 6H). Interestingly, treatment with brefeldin A, which inhibits LPL secretion, raised LPL levels in wild-type adipocytes but hardly in *Tmed5*-/- adipocytes, suggesting that the LPL-S accumulating in *Tmed5*-/- adipocytes cannot be secreted (Fig 6I). Indeed, EndoH treatment showed that brefeldin A did not visibly impact LPL-S levels in wild-type and *Tmed5*-/- adipocytes, and increased LPL-R much more strongly in wild-type than *Tmed5*-/- adipocytes (Fig 6I).

**Figure 6.**
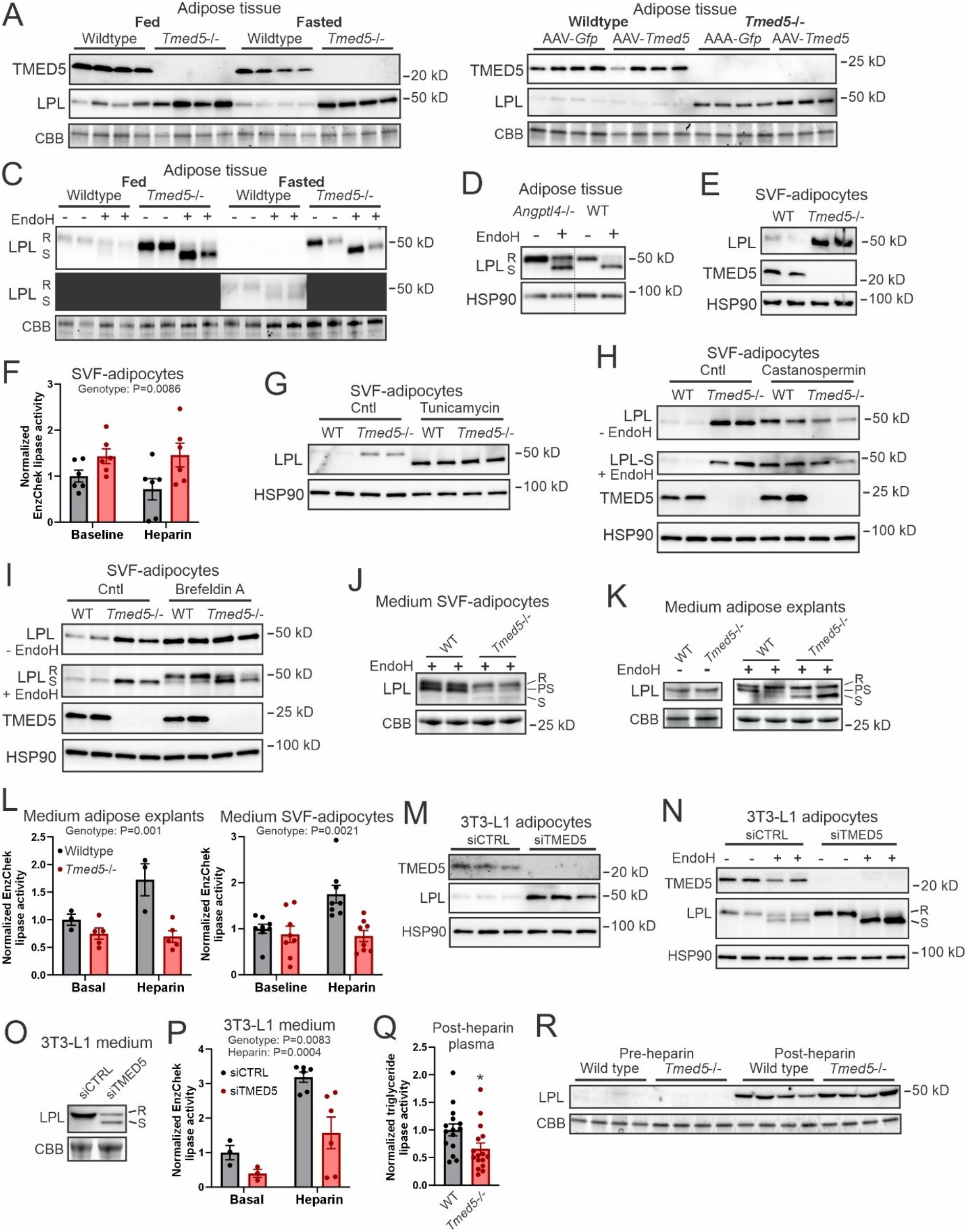
TMED5 deficiency is associated with a shift in adipose levels and secretion from EndoH-resistant LPL to EndoH-sensitive LPL. A) LPL protein levels in adipose tissue of fed and 24h-fasted female wild-type and *Tmed5*-/- mice. HSP90 was used as a loading control. B) LPL protein levels in the adipose tissue of female wild-type and *Tmed5*-/- mice injected with AAV-*Gfp* or AAV-*Tmed5*. C) LPL protein levels in adipose tissue of fed and 24h-fasted female wild-type and *Tmed5*-/- mice. Endonuclease H was used to distinguish different LPL glycoforms. EndoH-resistant LPL (complex oligosaccharides; Golgi and cell surface LPL) is indicated with R; EndoH-sensitive LPL (high-mannose oligosaccharides, ER LPL) is indicated with S. The bottom LPL blot is after prolonged exposure to visualize weakly abundant LPL in fasted wild-type mice. D) LPL protein levels in adipose tissue of male wild-type and *Angptl4*-/- mice. The grey dotted line indicates that lanes were not adjacent but pasted from different sections of the blot. E) LPL protein levels in SVF-derived adipocytes from wild-type and *Tmed5*-/- mice. F) EnzChek lipase activity in lysates of SVF-derived adipocytes. G) LPL protein levels in SVF-derived adipocytes treated with tunicamycin for 24h. H) LPL protein levels (+/- EndoH treatment) in SVF-derived adipocytes treated with Castanospermin for 24h. I) LPL protein levels (+/- EndoH treatment) in SVF-derived adipocytes treated with Brefeldin A for 2h. J) LPL protein in EndoH-treated medium of SVF-derived adipocytes. K) LPL protein in EndoH-treated medium of adipose explants. L) EnzChek lipase activity in the medium of adipose explants and SVF-derived adipocytes collected in the presence and absence of heparin. M) TMED5 and LPL protein levels in 3T3-L1 adipocytes treated with control siRNA or *Tmed5* siRNA for 24 hours. N) TMED5 and LPL protein in EndoH-treated lysates of 3T3-L1 adipocytes. O) LPL protein in EndoH-treated medium of 3T3-L1 adipocytes. P) EnzChek lipase activity in the medium of 3T3-L1 adipocytes collected in the presence and absence of heparin. Q) Triglyceride lipase activity in post-heparin plasma of 24h-fasted female wild-type and *Tmed5*-/- mice (N=15-16/group). R) LPL protein levels in pre- and post-heparin plasma of 24h-fasted female wild-type and *Tmed5*-/- mice. Data were analyzed using two-way ANOVA. CBB, Coomassie Brilliant Blue.

To study the impact of TMED5 deficiency on LPL secretion, we measured the different LPL glycoforms in the medium of the cultured adipocytes. Three secreted LPL glycoforms were detected (Fig 6J), as previously reported ^50^. Secretion of LPL-R and LPL-PS (LPL partially sensitive to EndoH, migrating between LPL-R and LPL-S) was reduced in the *Tmed5*-/- compared to wild-type adipocytes, whereas secretion of LPL-S was increased (Fig 6J). A shift to LPL-S was also observed in the medium of *Tmed5*-/- adipose tissue explants (Fig 6K). Consistent with the shift from active LPL-PS to partially active LPL-S, lipase activity was significantly lower in the medium of *Tmed5*-/- adipocytes and explants compared to wild-type (Fig 6L). To validate these data, we silenced *Tmed5* in 3T3-L1 adipocytes. *Tmed5* silencing markedly increased intracellular LPL accumulation (Fig 6M). The increase in LPL content was entirely caused by an increase in LPL-S (Fig 6N). After *Tmed5* silencing, secreted LPL shifted from LPL-R to LPL-S (Fig 6O). In parallel with the lower LPL-R levels, lipase activity in the medium was significantly reduced by *Tmed5* silencing (Fig 6P). These data indicate that TMED5 deficiency leads to the adipose accumulation of immature N-glycosylated LPL-S downstream of glucose trimming, concomitant with decreased secretion of glycomature LPL-R and lipase activity.

In line with the decreased secreted lipase activity by TMED5-deficient adipocytes and explants, post-heparin plasma lipase activity was significantly reduced in *Tmed5*-/- mice (Fig 6Q), whereas post-heparin plasma LPL protein levels were unaltered (Fig 6R). Unfortunately, we were unable to visualize LPL-R and LPL-S in post-heparin plasma. Collectively, these data show that TMED5 deficiency disrupts the glycomaturation of LPL, causing the accumulation of immature LPL-S. In contrast, production and secretion of glycomature LPL-R are impaired, leading to decreased secreted LPL activity, which likely contributes to increased plasma triglycerides in *Tmed5*-/- mice.

## DISCUSSION

In this study, we identify TMED5 as a novel determinant of plasma cholesterol and triglyceride levels by supporting the intracellular processing of LIPC and LPL in liver and adipose tissue, respectively. Our main findings are: 1) TMED5 is a direct transcriptional target of PPARα in the liver and PPARγ in adipose tissue; 2) TMED5 deficiency raises plasma cholesterol and triglyceride levels by about 30-40% consistently across sex, nutritional status, and multiple studies; 3) Restoration of TMED5 levels in the liver of *Tmed5*-/- mice normalized plasma cholesterol but not triglycerides; 4) TMED5 deficiency disrupts the glycomaturation of LPL and LIPC, thereby leading to the accumulation and secretion of immature glycoforms of LIPC in the liver and of LPL in adipose tissue. Collectively, our data indicate that TMED5 lowers plasma HDL cholesterol and triglycerides by supporting the glycosylation and maturation of LIPC and LPL along the ER-Golgi secretory axis.

What mechanism underlies the increased plasma HDL cholesterol levels in *Tmed5*-/- mice? Since hepatic restoration of TMED5 in *Tmed5*-/- mice completely normalized hepatic LIPC and plasma HDL cholesterol levels, it is reasonable to argue that the elevated HDL cholesterol is likely caused by disruption of LIPC action. This is where it gets complicated, though. LIPC carries both triglyceride hydrolase and phospholipase activity. By interfering with the normal glycosylation of LIPC, the impact of TMED5 deficiency on LIPC activity is likely complex, and may involve differential effects on enzymatic and non-enzymatic functions of LIPC, intracellular and secreted LIPC function, triglyceride hydrolase and phospholipase activity, and may even depend on the type of enzymatic substrate used (e.g. natural vs. synthetic). We find that secreted and circulating LIPC phospholipase activity are decreased in *Tmed5*-/- mice. Although other mechanisms cannot be excluded, we propose that the decrease in secreted and circulating LIPC phospholipase activity accounts for the increase in plasma HDL cholesterol.

Similarly, what mechanism explains the elevated plasma triglycerides in *Tmed5*-/- mice? Whereas liver-secreted phospholipase is decreased in *Tmed5*-/- mice, secreted triglyceride hydrolase activity is increased, which is expected to decrease rather than increase plasma triglycerides. In contrast, secreted and circulating LPL activity are markedly reduced by TMED5 deficiency, consequent to the defective glycomaturation of LPL. We hypothesize that this effect overrides the increased hepatic lipase secretion, thereby raising plasma triglycerides.

Members of the TMED protein family mediate cargo recognition, sorting, and vesicular trafficking between the ER and Golgi. So far, TMED5 has been proposed to be involved in the transport and secretion of selected proteins, including WNT ligands^46^. However, the specific biochemical mechanism targeted by TMED5 and its potential role in lipid metabolism have not been studied thus far. Intriguingly, in silico analyses revealed that TMED5 expression across human tissues and in liver samples correlates most strongly with genes involved in asparagine-linked N-glycosylation. Supporting the link between TMED5 and glycosylation, we find that TMED5 regulates the glycosylation of LPL/LIPC. How TMED5 modulates LPL/LIPC glycosylation remains unclear. It is possible that TMED5 governs the trafficking of LPL/LIPC through the ER–Golgi pathway, thereby altering LPL/LIPC exposure to glycan processing. Alternatively, TMED5 may be involved in the transport of proteins involved in glycan remodeling of LPL/LIPC to the appropriate location in the ER/Golgi. TMED5 deficiency was previously found to impair the incorporation of glycosylphosphatidylinositol-anchored proteins (GPI-APs) into coat protein complex II-coated transport vesicles^23^, suggesting that TMED5 may be specifically important for GPI-AP transport in mammalian cells. However, neither LIPC nor LPL is a GPI-AP. As TMED5 silencing has been shown to disrupt Golgi organization in HepG2 cells^22^, TMED5 may also regulate LPL/LIPC glycomaturation indirectly by maintaining ER–Golgi structural integrity. However, this scenario is difficult to reconcile with the specific regulation of TMED5 by the master regulator of hepatic lipid metabolism, PPARα. In addition, one would expect proteomics to show more widespread changes in protein abundance.

Members of the TMED protein family are known to form oligomeric complexes, particularly hetero-oligomers containing different TMED proteins^61^. Hence, it is possible that TMED5 influences LPL/LIPC glycomaturation in partnership with other TMED family members. Interestingly, the BioPlex database, which maps protein–protein interactions using affinity-purification mass spectrometry, suggests that TMED5 can physically interact with TMED2, TMED9, and TMED10, which confirms previous co-immunoprecipitation studies showing that TMED5 forms hetero-oligomeric complexes with TMED9 and TMED10^22^. Co-expression analysis indicated a strong correlation at the mRNA level between TMED5 and other TMED proteins, including TMED2 and TMED10, across multiple human tissues and in the liver across multiple human subjects. Hence, it is reasonable to hypothesize that TMED5 may regulate LPL/LIPC as part of a protein complex with other TMED members.

While LIPC is known to be glycosylated, further understanding of the regulation of LIPC glycosylation is limited. Our data suggest that in the absence of TMED5, LIPC glycomaturation is disrupted, leading to the intracellular accumulation of an immature LIPC glycoform(s) (LIPC*)(Fig 7). An important question is how TMED5 deficiency increases total LIPC secretion. Previous studies in our department have shown that LIPC undergoes intracellular degradation during maturation and suggest that intracellular degradation influences LIPC secretion^62^. Based on studies on LPL, which show that mature LPL undergoes regulated degradation induced by ANGPTL4^18,63^, we hypothesize that regulated degradation targets glycomature LIPC, but not immature LIPC*. Consequently, when LIPC glycosylation is impaired, as observed in TMED5-deficient liver, LIPC* accumulates and is secreted, leading to increased total LIPC secretion and pre-heparin plasma lipase activity. At the same time, intracellular levels and secretion of glycomature LIPC are decreased, leading to reduced pre-heparin plasma phospholipase activity.

**Figure 7.**
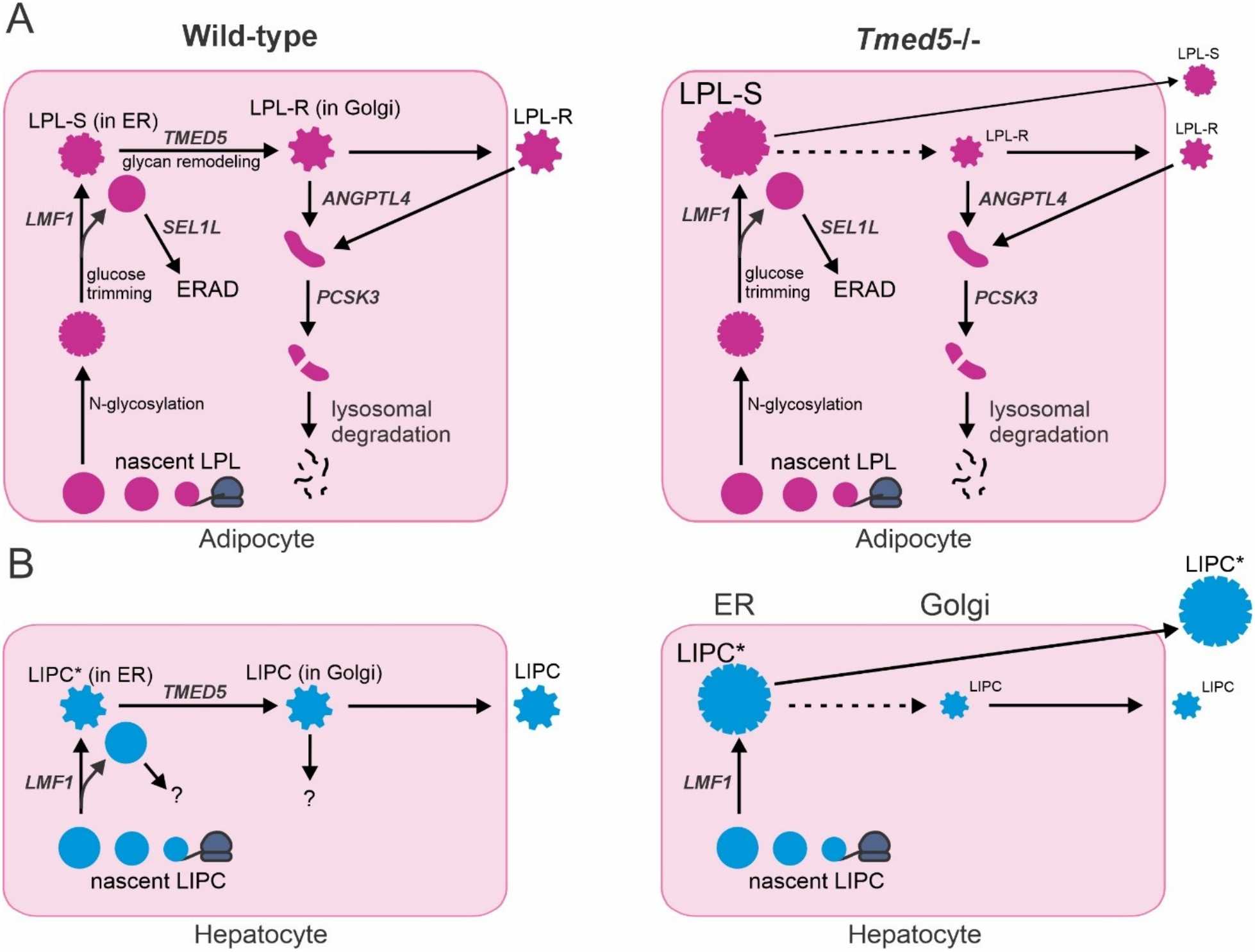
Model of the role of TMED5 in LPL and LIPC glycomaturation. A) LPL that has survived ER-associated degradation is transferred to the Golgi, where it undergoes additional glycosylation steps and formation of complex-type N-glycans, yielding EndoH-resistant LPL (LPL-R). We hypothesize that TMED5 acts downstream of the α-glucosidase-mediated glucose-trimming of N-glycosylated LPL in the ER, possibly by promoting the transport of LPL from the ER to the Golgi, thereby guiding LPL to the appropriate glycosylation enzymes in the Golgi, or by supporting the transport of specific glycosylation enzymes to the appropriate locations in the Golgi. LPL-R is subsequently degraded intracellularly, a process that is activated by ANGPTL4, or is secreted to the cell surface to be picked up by GPIHBP1 for delivery to the capillary surface. Our data indicate that in the absence of TMED5, LPL-S accumulates intracellularly, whereas the secretion of LPL-R is reduced, accounting for the reduction in secreted lipase activity. B) The intracellular processing of LIPC resembles that of LPL. Our data suggest that in the absence of TMED5, LIPC accumulates intracellularly in an immature glycoform(s) (LIPC*) that carries full triglyceride hydrolase activity but reduced phospholipase activity compared to fully mature LIPC. The secretion of this immature LIPC form is increased, whereas the secretion of glycomature LIPC is decreased.

Compared to LIPC, more is known about the processing and regulation of LPL. Newly synthesized LPL is translocated into the ER lumen, where it undergoes co-translational N-linked glycosylation through attachment of high-mannose oligosaccharides. Without these core glycans, LPL misfolds and remains trapped in the ER^64^. Subsequently, ER α-glucosidases trim the three outer glucose residues from the oligosaccharide chains, thereby allowing nascent LPL to enter the ER quality-control cycle. LPL that is misfolded is targeted for ERAD by SEL1L^8,65^. Next, LMF1 supports proper LPL folding and disulfide bond formation, possibly by affecting redox status and interacting with ER-resident chaperones such as ERp72, ERp44, ERdj5 and thioredoxin, before LPL is transferred to the Golgi ^7,66–68^. As LPL passes to the Golgi and matures, the mannose residues are trimmed down via Golgi mannosidase I, N-acetylglucosamine residues are added via N-acetylglucosaminyltransferases, and Golgi mannosidase II trims remaining outer mannoses, converting the glycans from EndoH-sensitive high-mannose forms (LPL-S) into Endo H-resistant complex structures (LPL-R). The final LPL maturation steps involve galactosyltransferases, sialyltransferases, and sulfation ^68^. Our data identify TMED5 as a novel factor required for the glycosylation and maturation of LPL along the ER-Golgi secretory pathway (Fig 7). Specifically, we find that TMED5 acts downstream of the α-glucosidase-mediated glucose-trimming of N-glycosylated LPL in the ER and upstream of formation of glycomature LPL-R in the Golgi, possibly by enabling LPL transport from ER to Golgi, thereby guiding LPL to the appropriate glycosylation enzymes in the Golgi. How TMED5 fits into the intracellular LPL processing pathways regulated by LMF1 and SEL1L remains unclear. Published data leave unresolved how LMF1 deficiency affects the relative abundance of LPL-S and LPL-R, limiting comparison with TMED5 deficiency. In adipocytes, deficiency of either TMED5 or SEL1L leads to LPL-S accumulation, raising the possibility that the two proteins may collaborate in LPL maturation ^8,65^. Further studies are necessary to identify the exact mechanism of LPL regulation by TMED5.

LIPC and LPL are part of an extracellular lipase family that also includes LIPG. LIPG hydrolyzes phospholipids in HDL, promoting HDL catabolism and cholesterol clearance ^69–71^. In addition, LIPG contributes to the catabolism of triglyceride-rich lipoproteins by remodeling their phospholipids and facilitating LPL-mediated triglyceride hydrolysis and remnant clearance. Intriguingly, BioPlex identified LIPG as a binding partner of TMED5. However, post-heparin phospholipase activity, which mostly reflects LIPG activity, was not different between wild-type and *Tmed5*-/- mice. Future studies should investigate the role of TMED5 in the intracellular processing of LIPG. Unfortunately, these studies are hampered by the lack of a specific antibody.

TMED5 was identified by screening for novel target genes of PPARα in mouse and human liver. We show robust induction of TMED5 by PPARα agonists *in vitro* and *in vivo*, as well as PPARα-dependent induction of TMED5 in the liver during fasting. A PPAR binding site was identified at the start of the first intron of the mouse and human *Tmed5* genes, establishing TMED5 as a PPARα target. Agonists for PPARα are well-known to lower plasma triglyceride levels. To what extent upregulation of TMED5 may contribute to the triglyceride-lowering effect of PPARα agonists is unclear. LIPC and LPL are direct targets of PPARα and PPARγ. Accordingly, the co-regulation of TMED5 and LIPC/LPL by PPARs may ensure that the induction of LIPC/LPL gene transcription is accompanied by a concurrent activation of their processing in the ER/Golgi.

Our studies also have limitations. First, we used whole-body *Tmed5*-/- mice. Restoration of TMED5 in the liver of *Tmed5*-/- mice normalized plasma cholesterol, suggesting that the impact of TMED5 deficiency on plasma cholesterol is entirely mediated by hepatic TMED5. Nonetheless, adipocyte- and hepatocyte-specific TMED5-deficient mice would be useful to define the role of adipose and hepatic TMED5 in regulating plasma cholesterol and triglycerides. Second, the effect of TMED5 deficiency was only studied in normolipidemic mice. It would be of interest to study the impact of TMED5 on lipoprotein levels in hyperlipidemic mice. Third, we did not dissect the specific glycosylation steps impacted by TMED5 deficiency in the liver.

In conclusion, TMED5 is a novel determinant of plasma triglycerides and cholesterol by supporting the intracellular processing of LPL and LIPC. Our data reveal a new pathway for the regulation of plasma lipids by promoting the glycomaturation of LPL and LIPC.

## Author contributions

Conceptualization: MiD, MeD, FL, JAK, BvdS, SK; Formal analysis: MiD, MeD, JCW, SK; Funding acquisition: MiD, SK; Investigation: MiD, MeD, JCW, SK; Methodology: MiD, MeD, JAK, BvdS, SK; Visualization: MiD, MeD, SK; Writing – original draft: MiD, MeD, SK; Writing – review & editing: MiD, MeD, FL, JCW, JAK, BvdS, SK

## Acknowledgments

The research in this manuscript was supported by funding from the Netherlands Cardiovascular Research Initiative (CVON2014-02 ENERGISE, an initiative with support of the Dutch Heart Foundation), the Novo Nordisk Foundation, Wageningen University, and Cornell University. Mingjuan Deng was supported by a Postdoctoral fellowship from the American Heart Association.

## Declaration of generative AI and AI-assisted technologies in the manuscript preparation process

During the preparation of this work, the authors used ChatGPT or Microsoft CoPilot to search the scientific literature, find research protocols, and improve the readability of the manuscript. After using this tool, the authors reviewed and edited the content as needed and take full responsibility for the content of the manuscript.

## Resource availability

### Lead contact

Requests for further information and resources should be directed to and will be fulfilled by the lead contact, Sander Kersten.

### Materials availability

All unique/stable reagents generated in this study are available from the lead contact with a completed materials transfer agreement.

## Data and code availability

All transcriptomics data have been deposited at GEO and will be publicly available as of the date of publication.

Any additional information required to reanalyze the data reported in this paper is available from the lead contact upon request.

