## Supplemental Figures and Methods for "Trafficking protein TMED5 regulates plasma cholesterol and triglycerides by promoting the intracellular glycomaturation of LPL and LIPC"

### SUPPLEMENTAL METHODS

#### Subcellular fractionation

HEPA 1-6 cells were cultured in Dulbecco's modified Eagle's medium supplemented with 10% fetal calf serum and antibiotics (penicillin and streptomycin). Cells were cultured at 37 °C in 5% $CO_2$. Different cellular fractions were isolated using lysis buffers with escalating detergent strengths combined with centrifugation, as previously described (1). Hepa 1-6 cells cultured in 6-well plates were harvested using 400 μL of lysis buffer A supplemented with 4 μL of protease inhibitor. The lysed cells were mildly shaken for 10 minutes at 4 °C and centrifuged at 2000 x g for 10 minutes at 4 °C. The supernatant contains cytosolic proteins (CP). The pellet was resuspended in 400 μL lysis buffer B supplemented with 4 μl of protease inhibitor, incubated on ice for 30 minutes and centrifuged at 7000 x g for 10 minutes at 4 °C. The supernatant contains membrane-bound organelle protein (MBP). The pellet was resuspended in 400 μL lysis buffer C supplemented with 4 μL of protease inhibitor, incubated in a shaker for 30 minutes at 4 °C, and centrifuged at 7800 x g for 10 minutes at 4 °C. The supernatant contains nuclear proteins (NP).

#### ChIP-SEQ

Chromatin immunoprecipitation coupled to sequencing (ChIP-SEQ) data sets from 3T3-L1 cells (GSE13511) (2) and mouse eWAT and BAT, either whole tissue (GSE43763) (3) or primary in vitro-differentiated adipocytes (GSE41481) (4), were obtained from the Gene Expression Omnibus database. PPARγ peaks in mouse adipocytes were identified with default settings and scanned for the presence of known motifs using HOMER (5). The University of California, Santa Cruz, genome browser was used for visualization (6).

#### Liver cholesterol

Liver cholesterol content was determined using Folch extraction. Briefly, 750 uL of chloroform:methanol (2:1) was added to frozen tissue samples (30-60 mg), followed by homogenization using Tissuelyser. After centrifugation at 10,000g for 10 min, 500 uL of supernatant was transferred to a new tube, to which 150 uL of 150 mM NaCl was added. After additional centrifugation at 700g for 5 min, 200 uL of the bottom fraction was added to a tube containing 40 uL of Triton:chloroform (1:1). After drying overnight, the pellet was dissolved in 100 uL of $dH_2O$, followed by measurement of cholesterol using an enzymatic kit (Elabscience, cholesterol colorimetric assay kit E-BC-K109-S-100).

### SUPPLEMENTAL FIGURES

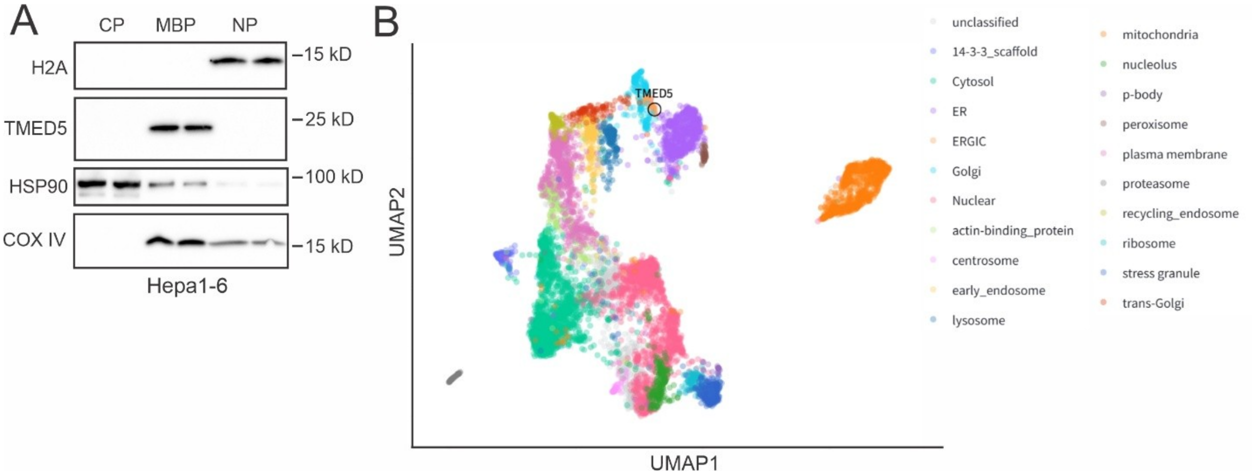


**Sup Fig 1. TMED5 localizes to the ER–Golgi Intermediate Compartment (ERGIC)**

A) TMED5 protein levels across different subcellular fractions in Hepa 1-6 cells. Cytosolic proteins (CP), membrane-bound organelle protein (MBP) and nuclei protein (NP). B) UMAP of protein subcellular localization showing TMED5 localization to the ERGIC. (https://organelles.sf.czbiohub.org/Subcellular_UMAP).

A

| Gene Name | Description | Corr. Value | P value |
| --- | --- | --- | --- |
| CD164 | CD164 molecule | 0.727 | 1.731e-7 |
| LYSMD3 | LysM domain containing 3 | 0.704 | 2.109e-7 |
| TRAM1 | translocation associated membrane protein 1 | 0.704 | 2.109e-7 |
| TMED7 | transmembrane p24 trafficking protein 7 | 0.695 | 2.275e-7 |
| YME1L1 | YME1 like 1 ATPase | 0.693 | 2.313e-7 |
| SPCS3 | signal peptidase complex subunit 3 | 0.68 | 2.575e-7 |
| MAGT1 | magnesium transporter 1 | 0.676 | 2.661e-7 |
| ZMPSTE24 | zinc metallopeptidase STE24 | 0.676 | 2.661e-7 |
| CCDC47 | coiled-coil domain containing 47 | 0.674 | 2.705e-7 |
| TM9SF2 | transmembrane 9 superfamily member 2 | 0.674 | 2.705e-7 |
| SNX4 | sorting nexin 4 | 0.669 | 2.817e-7 |
| ARMT1 | acidic residue methyltransferase 1 | 0.666 | 2.887e-7 |
| DERL1 | derlin 1 | 0.66 | 3.03e-7 |
| CMPK1 | cytidine/uridine monophosphate kinase 1 | 0.657 | 3.104e-7 |
| SRP54 | signal recognition particle 54 | 0.655 | 3.154e-7 |
| TMED2 | transmembrane p24 trafficking protein 2 | 0.655 | 3.154e-7 |
| CAPZA2 | capping actin protein of muscle Z-line subunit alpha 2 | 0.654 | 3.179e-7 |
| LAMP2 | lysosomal associated membrane protein 2 | 0.653 | 3.205e-7 |
| TMED10 | transmembrane p24 trafficking protein 10 | 0.647 | 3.362e-7 |
| TMEM123 | transmembrane protein 123 | 0.645 | 3.416e-7 |
| ATP13A3 | ATPase 13A3 | 0.644 | 3.444e-7 |
| NAA50 | N(alpha)-acetyltransferase 50, NatE catalytic subunit | 0.643 | 3.471e-7 |
| VAMP7 | vesicle associated membrane protein 7 | 0.643 | 3.471e-7 |
| CDV3 | CDV3 homolog | 0.641 | 3.527e-7 |
| PRDX3 | peroxiredoxin 3 | 0.641 | 3.527e-7 |
| SEL1L | SEL1L, ERAD E3 ligase adaptor subunit | 0.641 | 3.527e-7 |
| SCYL2 | SCY1 like pseudokinase 2 | 0.638 | 3.612e-7 |
| CHUK | conserved helix-loop-helix ubiquitous kinase | 0.637 | 3.641e-7 |
| ERP44 | endoplasmic reticulum protein 44 | 0.636 | 3.67e-7 |
| UHMK1 | U2AF homology motif kinase 1 | 0.636 | 3.67e-7 |

B

| Gene Name | Description | Corr. Value | P value |
| --- | --- | --- | --- |
| STT3B | STT3 oligosaccharyltransferase complex cat. subunit B | 0.914 | 6.049E-90 |
| TMED2 | Transmembrane p24 trafficking protein 2 | 0.899 | 2.018E-82 |
| IDE | Insulin degrading enzyme | 0.898 | 1.237E-81 |
| SELENOF | Selenoprotein F | 0.894 | 3.497E-80 |
| ARCN1 | Archain 1 | 0.892 | 2.474E-79 |
| CANX | Calnexin | 0.889 | 4.004E-78 |
| SLC30A5 | Solute carrier family 30 member 5 | 0.887 | 6.314E-77 |
| SPCS3 | Signal peptidase complex subunit 3 | 0.886 | 1.098E-76 |
| DNAJC3 | DnaJ heat shock protein family (Hsp40) member C3 | 0.886 | 1.472E-76 |
| ERGIC2 | ER–Golgi intermediate compartment protein 2 | 0.885 | 3.213E-76 |
| UBXN4 | UBX domain protein 4 | 0.884 | 5.325E-76 |
| GOLGA5 | Golgin A5 | 0.883 | 1.339E-75 |
| USO1 | USO1 vesicle transport factor | 0.881 | 1.296E-74 |
| YIPF6 | Yip1 domain family member 6 | 0.879 | 6.676E-74 |
| OSBP | Oxysterol binding protein | 0.878 | 1.284E-73 |
| KDELR2 | KDEL endoplasmic reticulum protein retention receptor 2 | 0.874 | 2.939E-72 |
| UGGT1 | UDP-glucose glycoprotein glucosyltransferase 1 | 0.873 | 9.432E-72 |
| TMED10 | Transmembrane p24 trafficking protein 10 | 0.873 | 1.148E-71 |
| ZNF664 | Zinc finger protein 664 | 0.871 | 3.834E-71 |
| ERLEC1 | Endoplasmic reticulum lectin 1 | 0.871 | 5.010E-71 |
| SEC24D | SEC24 homolog D, COPII coat complex component | 0.868 | 5.496E-70 |
| ATG4A | Autophagy related 4A cysteine peptidase | 0.867 | 1.485E-69 |
| ZMPSTE24 | Zinc metallopeptidase STE24 | 0.862 | 3.865E-68 |
| SLC30A6 | Solute carrier family 30 member 6 | 0.862 | 7.064E-68 |
| ERP44 | Endoplasmic reticulum protein 44 | 0.858 | 8.412E-67 |
| YIPF5 | Yip1 domain family member 5 | 0.857 | 1.405E-66 |
| SPCS2 | Signal peptidase complex subunit 2 | 0.857 | 1.474E-66 |
| MCFD2 | Multiple coagulation factor deficiency 2 | 0.856 | 3.091E-66 |
| TXNDC5 | Thioredoxin domain containing 5 | 0.855 | 6.848E-66 |
| UBE2J1 | Ubiquitin conjugating enzyme E2 J1 | 0.855 | 7.796E-66 |

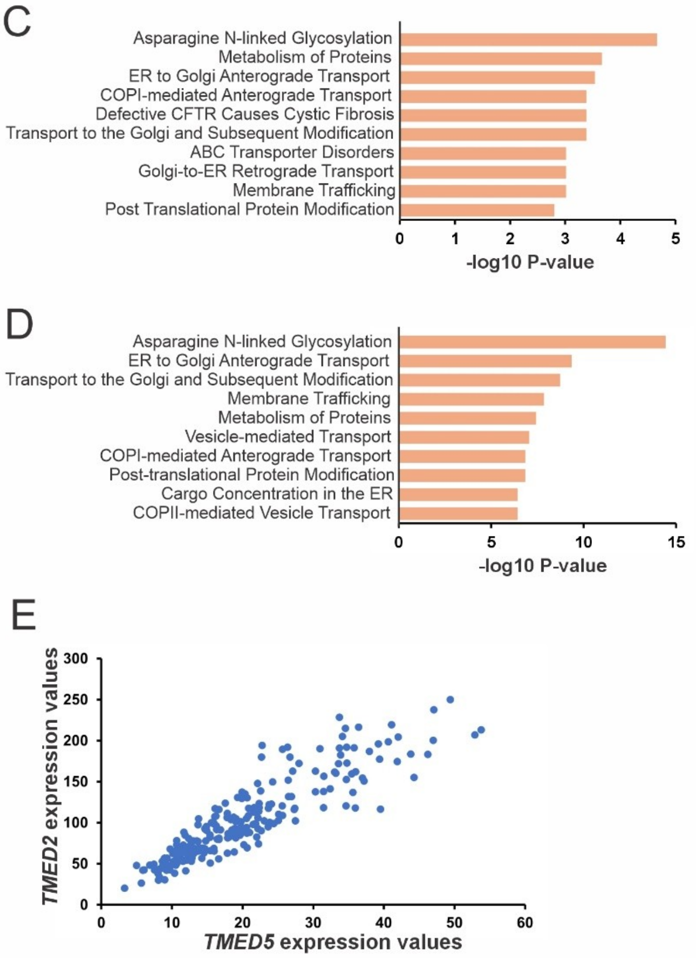


**Sup Fig 2. Expression correlation analysis of TMED5 across human tissues and within human liver**

A) Online expression correlation analysis (https://correlationanalyzer.bishop-lab.com/) showing the 30 genes most highly correlated with *TMED5* across tissues. B) Expression correlation analysis showing the 30 genes most highly correlated with *TMED5* in 226 human liver samples (GTEx database). C) EnrichR analysis of the top 50 genes most highly correlated with *TMED5* across tissues based on Correlation AnalyseR. D) EnrichR analysis of the top 50 genes most highly correlated with *TMED5* in 226 human liver samples. E) Correlation between TMED5 and TMED2 expression in 226 human liver samples.

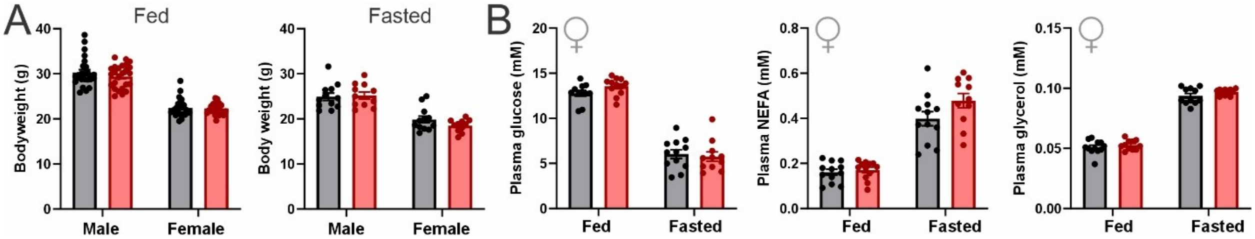



**Sup Fig 3. Impact of TMED5 deficiency on various outcomes in male and female mice**

A) Body weight in male and female wild-type and *Tmed5-/-* mice in fed and 16 h-fasted states (N=9-13/group). B) Plasma glucose, NEFA, and glycerol levels in female fed and 16h-fasted wild-type and *Tmed5-/-* mice (N=11-12/group).

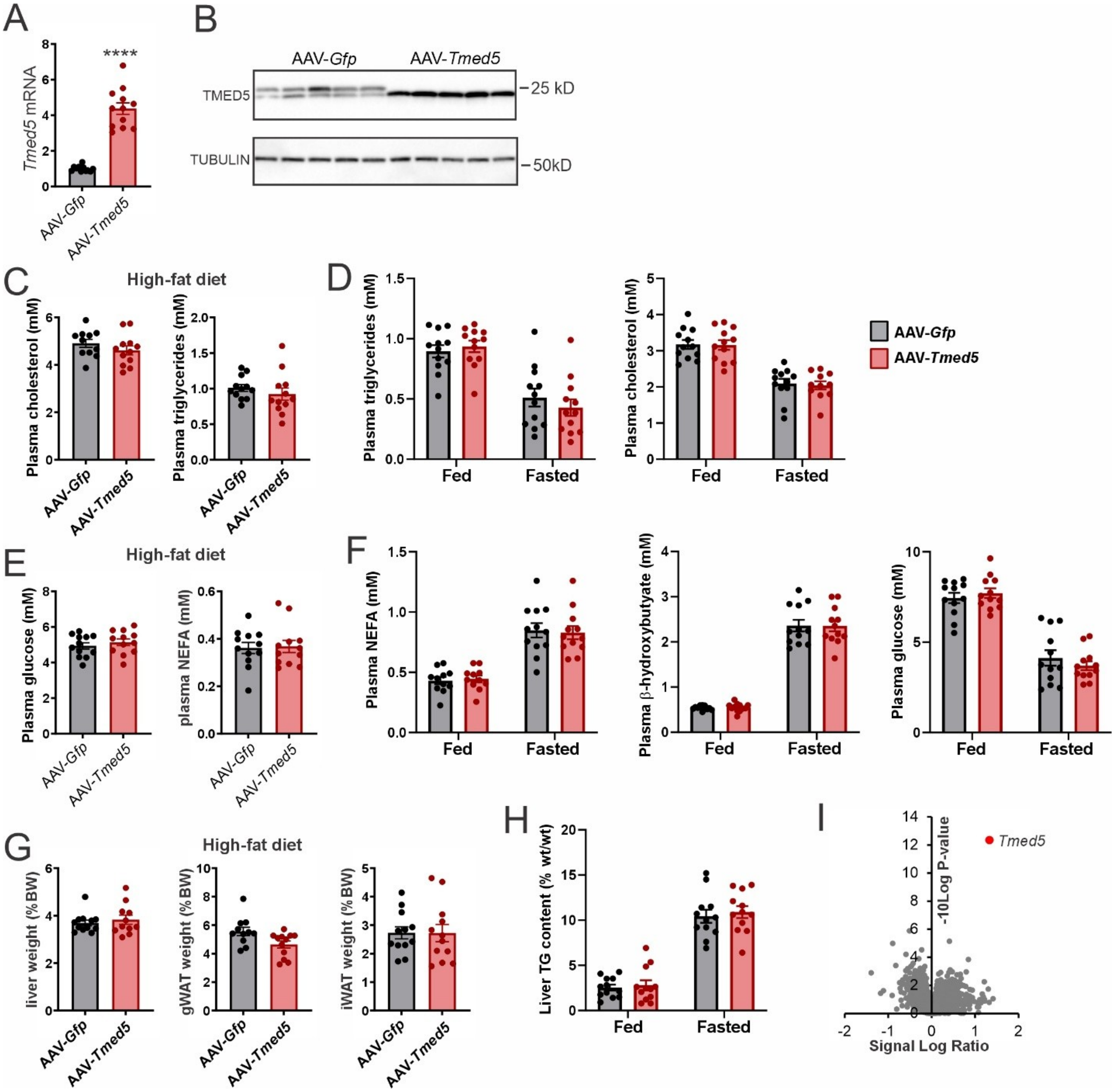



**Sup Fig 4. Hepatic overexpression of TMED5 does influence plasma metabolic parameters in diet-induced obese and fasted mice**

A) Hepatic *Tmed5* mRNA in mice injected with $6*10^{11}$ genomic copies of AAV-*Gfp* and AAV-*Tmed5* followed two weeks later by a switch to a high-fat diet for 11 weeks (n=11-12 per group) or followed three weeks later by 24 hour fasting (n=12 per group). B) TMED5 protein levels (n=5 per group). Tubulin was used as a loading control. C) Plasma levels of cholesterol and triglycerides in mice fed a high-fat diet. D) Plasma levels of cholesterol and triglycerides in fasted mice. E) Plasma levels of glucose and non-esterified fatty acids in mice fed a high-fat diet. F) Plasma levels of glucose, non-esterified fatty acids, and β-hydroxybutyrate in fasted mice. G) Weight of liver and gonadal and inguinal adipose tissue depots. H) Liver triglyceride content. I) Volcano plot showing the relation between mean signal log ratio (2log[fold change], x-axis) and the −10log of the P value (y-axis) for the comparison of the liver transcriptome between AAV-*Gfp* and AAV-*Tmed5* mice. Only *Tmed5* is significantly upregulated (n=8 per group). Error bars represent SE. Two-way ANOVA showed a significant effect of fasting on all parameters. An asterisk marks a significant difference compared to AAV-*Gfp* according to Student's t-test ($P < 0.0001$).

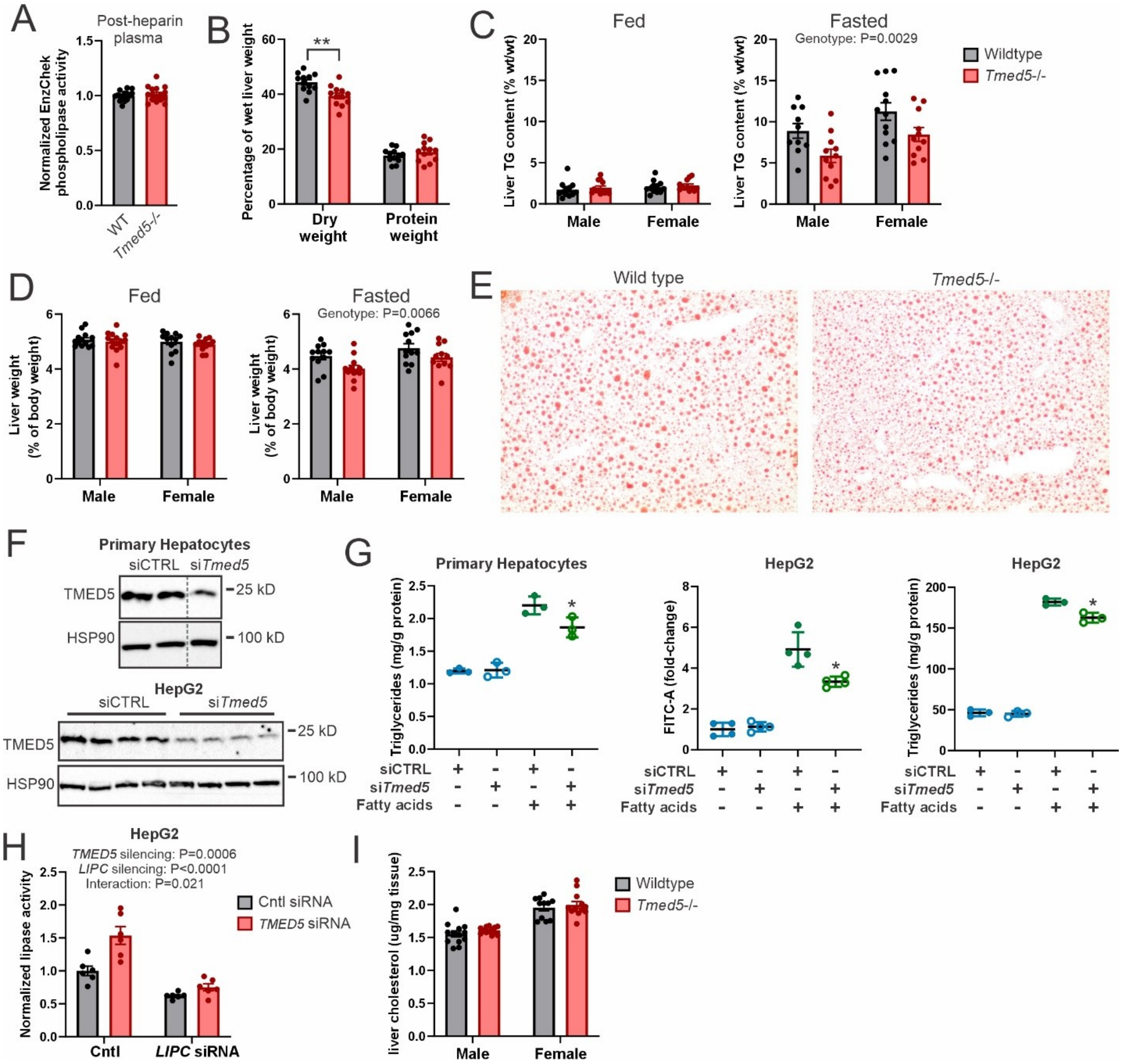



**Sup Fig 5. TMED5 deficiency lowers hepatic triglyceride content**

A) Post-heparin plasma phospholipase activity in 16h-fasted female wild-type and *Tmed5*-/- mice (N=15-16/group). B) Dry liver weight and protein content in 16h-fasted female wild-type and *Tmed5*-/- mice (N=12/group). C) Liver triglyceride content in male and female wild-type and *Tmed5*-/- mice in fed and 16 h-fasted states. N=10-14/group. D Liver weight in male and female wild-type and *Tmed5*-/- mice in fed and 16h-fasted states. N=11-15/group. E) Oil Red O staining of two representative livers of 16h-fasted female wild-type and *Tmed5*-/- mice. F) TMED5 protein levels in primary mouse hepatocytes or HepG2 cells treated with control siRNA or *Tmed5* siRNA for 24 hours. HSP90 was used as a loading control. G) Lipid content in primary mouse hepatocytes or HepG2 cells pre-treated with siRNAs for 24 hours and then incubated with 2% BSA control or 600 μM oleate:palmitate for 24 hours. Lipid content was measured by flow cytometry using Bodipy or chemical analysis. H) EnzChek lipase activity in lysates of HepG2 cells treated with control siRNA, *Tmed5* siRNA, or *Lipc* siRNA for 24 hours. I) Liver cholesterol levels in fed female wild-type and *Tmed5*-/- mice (N=12/group).

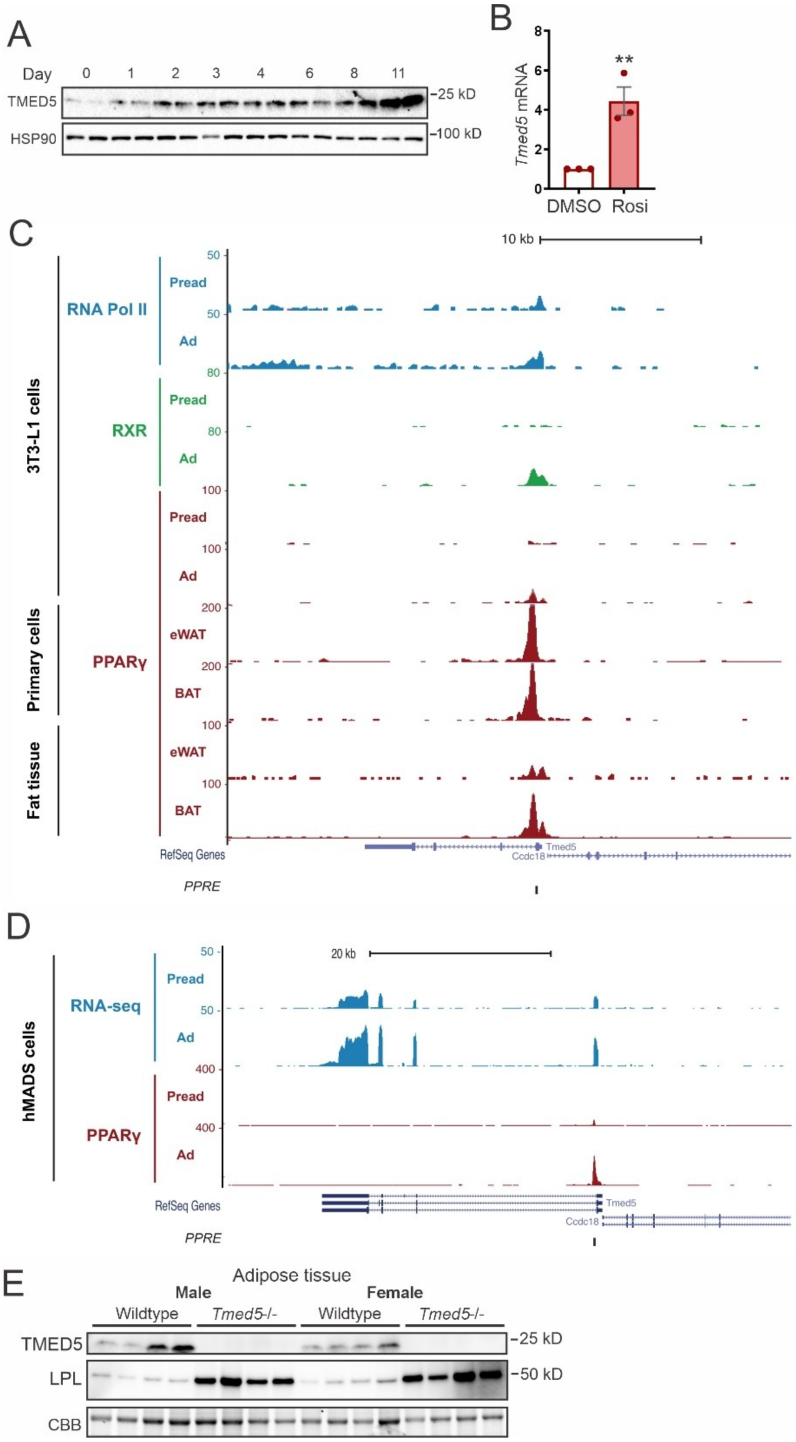


**Sup Fig 6. TMED5 is expressed in adipose tissue and increases during fat cell differentiation**

A) TMED5 protein levels during differentiation of stromal vascular fraction-derived mouse adipocytes. B) *Tmed5* mRNA in mature 3T3-L1 adipocytes treated with Rosiglitazone (5 μM, 24h). Asterisks mark a significant difference compared to control treatment according to Student's t-test (**P < 0.01). C) Screenshot of the mouse *Tmed5* locus showing ChIP-seq profiles of retinoid X receptor (RXR), PPARγ, and RNA polymerase II in 3T3-L1 preadipocytes and adipocytes, and PPARγ ChIP-seq profiles from eWAT and BAT (primary adipocytes and whole tissue). D) Screenshot of the human HILPDA locus showing RNA sequencing (RNA-seq) and PPARγ ChIP-seq profiles in hMADS preadipocytes and adipocytes. Ad, adipocytes; Pread, preadipocytes. E) LPL protein levels in adipose tissue of male and female 24h-fasted wild-type and *Tmed5-/-* mice.
